# A reference-calibrated snapshot framework for per-cell circadian amplitude reveals cell-type-resolved clock damping in human diabetic islets

**DOI:** 10.64898/2026.12.29.776307

**Authors:** Meng Wang, Mingchen Zhang, Ruiting Shen, Yueqiu Wang, Yande Zhou, Yiqiong Sun

## Abstract

Snapshots of dissociated single-cell transcriptomes lack sampling-time metadata, which renders circadian phase unidentifiable: a measured phase distribution confounds per-cell oscillator amplitude with inter-cellular coherence. We formalize this amplitude-coherence degeneracy and introduce a reference-calibrated framework that measures per-cell circadian amplitude with an orthonormalised template fitted on non-diabetic cells - a score validated against time-resolved gold standards (mouse islet time series, error 0.9 h; human synchronized-islet cells, 1.04 h), genetic perturbation (Bmal1-deficient tissues, ∼60% lower) and two independent probabilistic models (Tempo, scRITMO). Applying the framework across public human cohorts, we build the first cell-type-resolved clock-amplitude atlas of human pancreatic islets (48 donors; beta, alpha and delta cells; a 177-donor resource table, Table S1). In this atlas, T2D donor beta cells show reduced amplitude (1.445 vs 1.371; donor-level permutation p = 0.014), with prediabetic donors indistinguishable from non-diabetic donors; a four-dataset meta-analysis (g = 0.75, 95% CI 0.06-1.44, p = 0.034, I² = 55%; cluster-robust sensitivity p = 0.038) and a four-time-point adipose cosinor (0.830 vs 0.643, p = 0.026) confirm the damping across independent measurement types. Within beta cells the damping spans most subclusters and is dominated (∼80%) by cell-state change rather than the known compositional shift, and a quantitative amplitude-coherence sensitivity bounds the coherence-only explanation at 3.0% (versus 5.1% observed). Exploratory incretin (exendin-4/cAMP) data nominate a dosing-time hypothesis. Negative results (spatial transcriptomics, T1D, aging, donor-level GLP1R association) are reported.

## Introduction

Circadian clocks gate nearly every aspect of islet biology, from insulin granule docking to beta-cell transcriptional programs (1, 2). In humans, synchronized islet clocks exhibit robust 24-h transcriptome oscillations ex vivo (3), and bioluminescence recordings of isolated islets from donors with type 2 diabetes (T2D) show dampened oscillator amplitude and impaired synchronization capacity (2, 4), establishing clock attenuation as a cellular feature of diabetic islets. Whether - and how reproducibly - this attenuation manifests in population-scale human transcriptomic data has remained untested, because dissociated endocrine cells carry no sampling-time metadata, and single-cell snapshots confound circadian phase with technical noise.

The methodological gap is fundamental: in a snapshot of asynchronous cells, the classical readout of circadian organization - intercellular phase dispersion - is structurally unidentifiable, because per-cell oscillation amplitude and population phase coherence are jointly unidentifiable from snapshot marginals (amplitude-coherence degeneracy; Supplementary Note 1). Two recently introduced probabilistic frameworks, Tempo (9) and scRitmo (10), infer per-cell phases from count models, but both implicitly assume that amplitude is identifiable - an assumption that fails in unsynchronized snapshots - and neither was designed for disease-contrast analyses across donors.

Here we introduce a deliberately simple, transferable measure of per-cell circadian oscillator strength - the amplitude of a cell’s clock-gene profile projected onto a reference-fitted circular template - formalizing the amplitude-coherence degeneracy of snapshot data and the consistency of reference-calibrated amplitude estimation (Supplementary Note 1) - and validate it against temporal ground truths, against genetic ablation of the clock (Bmal1 knockout), and against two independent probabilistic methods. Applying the framework across human cohorts and a 48-donor islet atlas, we show that T2D is reproducibly associated with reduced islet-cell clock amplitude, with prediabetic donors indistinguishable from non-diabetic donors, and that the incretin pathway - the principal pharmacological axis of T2D - engages the islet clock in perturbation experiments. A recent preprint reported a T2D-associated beta-cell meta-program (beta-MP5) that includes the clock-output gene DBP among its 50 genes (16); here we quantify oscillator strength itself, a property that program-level analyses do not address.

## Results

### 1. A quantitative, identifiable measure of per-cell circadian oscillator strength

Circadian phase inference from single-cell transcriptomes is confounded by three properties of human endocrine datasets: sampling-time metadata is absent, cells are dissociated from asynchronized islets, and culture dampens rhythms. We first formalize a structural identifiability limit of snapshot data — the amplitude–coherence degeneracy: for the harmonic snapshot model z_cg = A_g·cos(θ_c−φ_g) + ε with i.i.d. cell phases of coherence κ, the per-gene second-order statistics constrain only P_g = A_g²·γ(κ,φ_g) + σ_g², so that the per-cell amplitude profile {A_g} and the population coherence κ are jointly unidentifiable — a one-parameter family of “weak-but-synchronized” and “strong-but-desynchronized” explanations reproduces identical marginal distributions (Supplementary Note 1, Proposition 1; Fig. 1a; family in Fig. S7a). Consequently, dispersion-based desynchrony estimates require external assumptions — reference gene sets or matched simulations, as used by Tempo (9) and scRitmo (10) — and in cultured, unsynchronized cells the classical readout carries no recoverable biological signal: in human islet single-cell data from cultured, dissociated cells (Camunas-Soler et al. (8); n=47 donors), the within-donor phase dispersion was 0.82±0.09, indistinguishable from the pure-noise floor (0.67) (Fig. S1). We therefore adopt the identifiable per-cell quantity: the rotation/reflection-invariant oscillator-strength (amplitude) score, computed by projecting each cell’s z-scored core clock-gene profile onto a circular template (Z_g ≈ a_g cosθ + b_g sinθ) fitted exclusively on normoglycemic reference cells and orthonormalised so that the per-cell projection is approximately rotation-invariant — an external reference that breaks the degeneracy, exactly as our simulations predict. Under this reference calibration the score is a consistent estimator of the per-cell amplitude (estimation RMSE decays as 1/√depth to a template floor; Supplementary Note 1, Proposition 2), and a power nomogram shows the design requirements for detecting disease contrasts at donor level (Fig. 1b).

**Figure 1:**
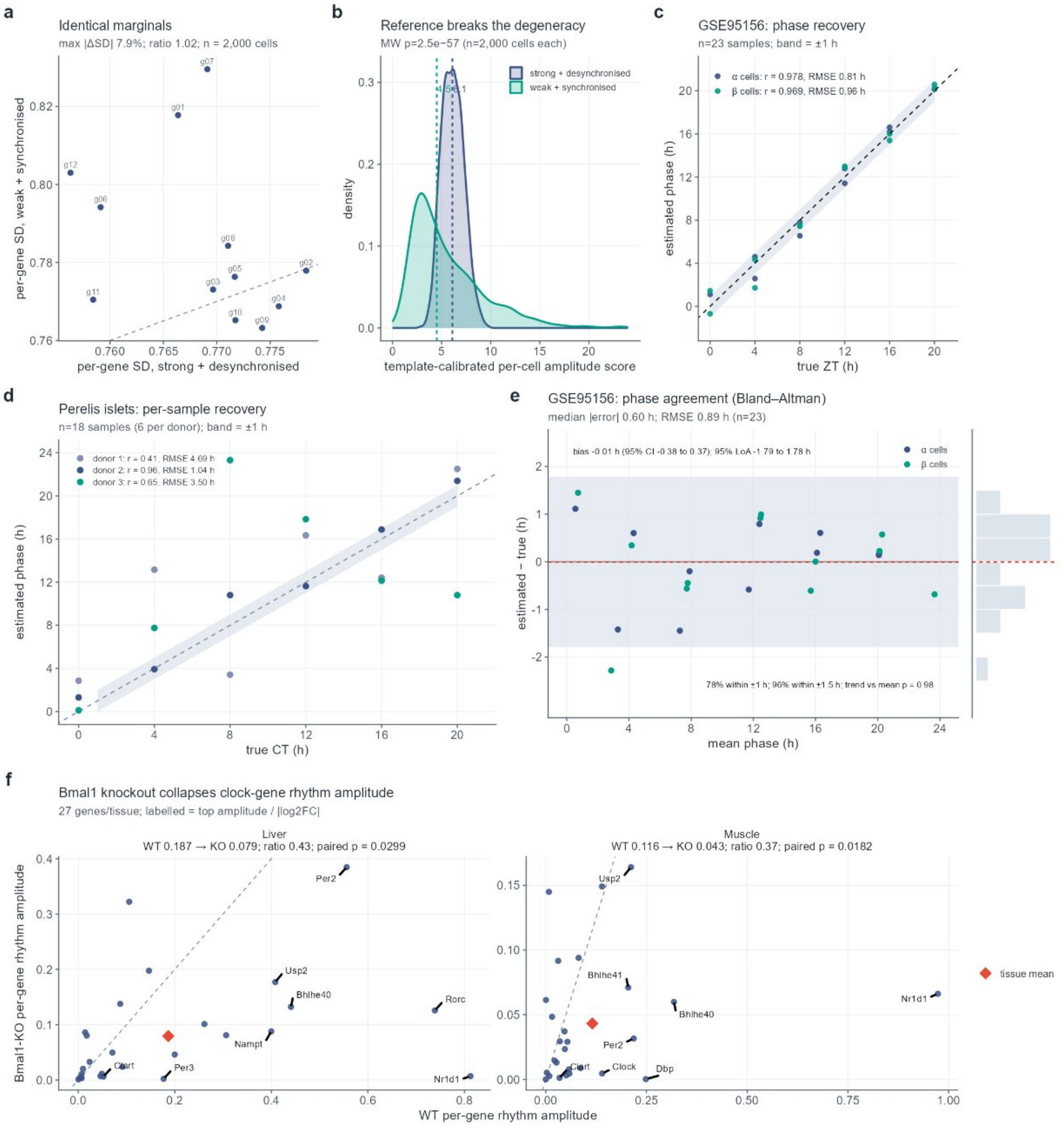
An identifiable amplitude score: amplitude–coherence degeneracy and validation. a. Amplitude–coherence degeneracy (Supplementary Note 1, Proposition 1): two populations — strong oscillators fully desynchronized (Pop A) vs weak oscillators synchronized (Pop B) — have indistinguishable per-gene marginal SDs (max |ΔSD| 7.9%; mean ratio 1.02; n = 2,000 cells each; 12 genes labelled). b. An external reference breaks the degeneracy: density distributions of the template-calibrated per-cell amplitude score for the two populations (dashed lines = medians, 6.1 vs 4.5; MW p=2.5e−57). c. Temporal validation in mouse islet α/β time series (Petrenko 2017, 6 timepoints × 2 replicates): estimated vs true zeitgeber time; circular correlations 0.978 (α) and 0.969 (β), RMSE 0.81 and 0.96 h; shaded band = ±1 h; n = 23 samples (one α replicate missing in the source data). One β sample at ZT0 (estimated 23.3 h) is shown wrapped to −0.7 h. d. Human islet validation (Perelis 2015, recount3, 3 donors × 6 CT): per-sample estimated vs true CT (donors colour-coded; legend gives circular correlation and RMSE; shaded band = ±1 h; dashed = identity); donor 2 circular correlation 0.963 (1.04-h error); donor heterogeneity; n = 18 samples (6 per donor). e. GSE95156 phase agreement (Bland–Altman): estimated − true phase difference vs mean phase (n = 23 samples, α/β colour-coded; right: distribution of differences). Dashed line = bias (−0.01 h; 95% CI −0.38 to 0.37); shaded band = 95% limits of agreement (−1.79 to 1.78 h); 78% of samples within ±1 h, 96% within ±1.5 h; trend across mean phase p = 0.98 (no proportional bias); median |error| 0.60 h; RMSE 0.89 h. f. Genetic validation (Bmal1 knockout, two harvest times NF4/NF16): per-gene circadian rhythm amplitude, WT vs KO, in mouse liver (mean 0.187->0.079; ratio 0.43; paired two-sided p=0.030) and skeletal muscle (0.116->0.043; ratio 0.37; p=0.018); n = 27 clock genes per tissue; dashed line = identity; red diamond = tissue mean (legend); labels = top-6 amplitude + top-3 |log2FC| genes.

### 2. Validation against known temporal ground truth

We validated the template machinery on two datasets with known sampling times. In the mouse islet α- and β-cell time series (1; six timepoints, two replicates), the estimated per-sample phases recovered the true zeitgeber time with circular correlations of 0.978 (α) and 0.969 (β), replicate phase agreement of 10.6–14.0°, and phase marching of ≈60° per 4-h step (Fig. 1c); a pooled fit recovered the α–β clock phase offset (mean −17.5°, ≈1.2 h across same-ZT pairs; magnitude/direction consistent with the ∼1.5-h offset reported by Petrenko et al. (1)) (Fig. S7b). In synchronized human islets (3; three donors, CT0–20, gene counts via recount3), a cross-template design recovered time with 1.04-h error in donor 2 (circular correlation 0.963) and 3.5-h error in donor 3, while donor 1 showed weak 24-h structure (0.41), consistent with the known fragility and donor heterogeneity of in-vitro human islet clocks (Fig. 1d). The per-sample absolute phase error on GSE95156 was 0.60 h (median; RMSE 0.89 h; Fig. 1e), of the same order as published errors from other methods on bulk datasets (CHIRAL 1.8 h (17); Tempo 1.9–3.8 h (9); a 2026 benchmark reported mean MAE 1.80 h for CHIRAL, 2.49–2.80 h for TEMPO and 2.15–2.20 h for clock-gene baselines (18); different datasets and metrics, so this is context rather than a head-to-head benchmark; Supplementary Table S8). Genetic validation. To test whether the amplitude score tracks clock function rather than expression covariance, we applied it to Bmal1-knockout (KO) mouse tissues with two harvest times (NF4/NF16): in both liver and skeletal muscle, the clock-gene rhythm amplitude collapsed in KO mice (liver 0.187->0.079, KO/WT ratio 0.43, paired two-sided p=0.030; muscle 0.116->0.043, ratio 0.37, p=0.018), with canonical BMAL1 targets (Dbp, Nr1d1, Nr1d2, Per2, Per3, Bhlhe40) falling up to 100-fold in amplitude (Fig. 1f; Supplementary Table S7).

### 3. Reduced clock amplitude in T2D subcutaneous adipose tissue (disease × time)

In human subcutaneous adipose bulk RNA-seq across four clock times in 6 healthy and 6 T2D subjects (GSE104674), per-subject cosinor amplitudes of core clock genes were lower in T2D: aggregate amplitude 0.643 vs 0.830 (Mann–Whitney p=0.026); the strongest per-gene reductions were NR1D1 (p=0.009), PER1 (p=0.015), PER3 (p=0.015) and NR1D2 (p=0.041) (Fig. 2a). Group-level cosinor (subject fixed effects) showed a near-halving of rhythmic transcripts in T2D (FDR<0.1: 636 vs 249 genes; FDR<0.05: 305 vs 121), with loss of significance for DBP (q 0.008->0.214), CRY2 (0.014->0.113), RORA (0.037->0.547) and CLOCK (0.098->0.430), while ARNTL, PER1–3, NR1D1/2, TEF and HLF remained rhythmic (Supplementary Table S2).

**Figure 2:**
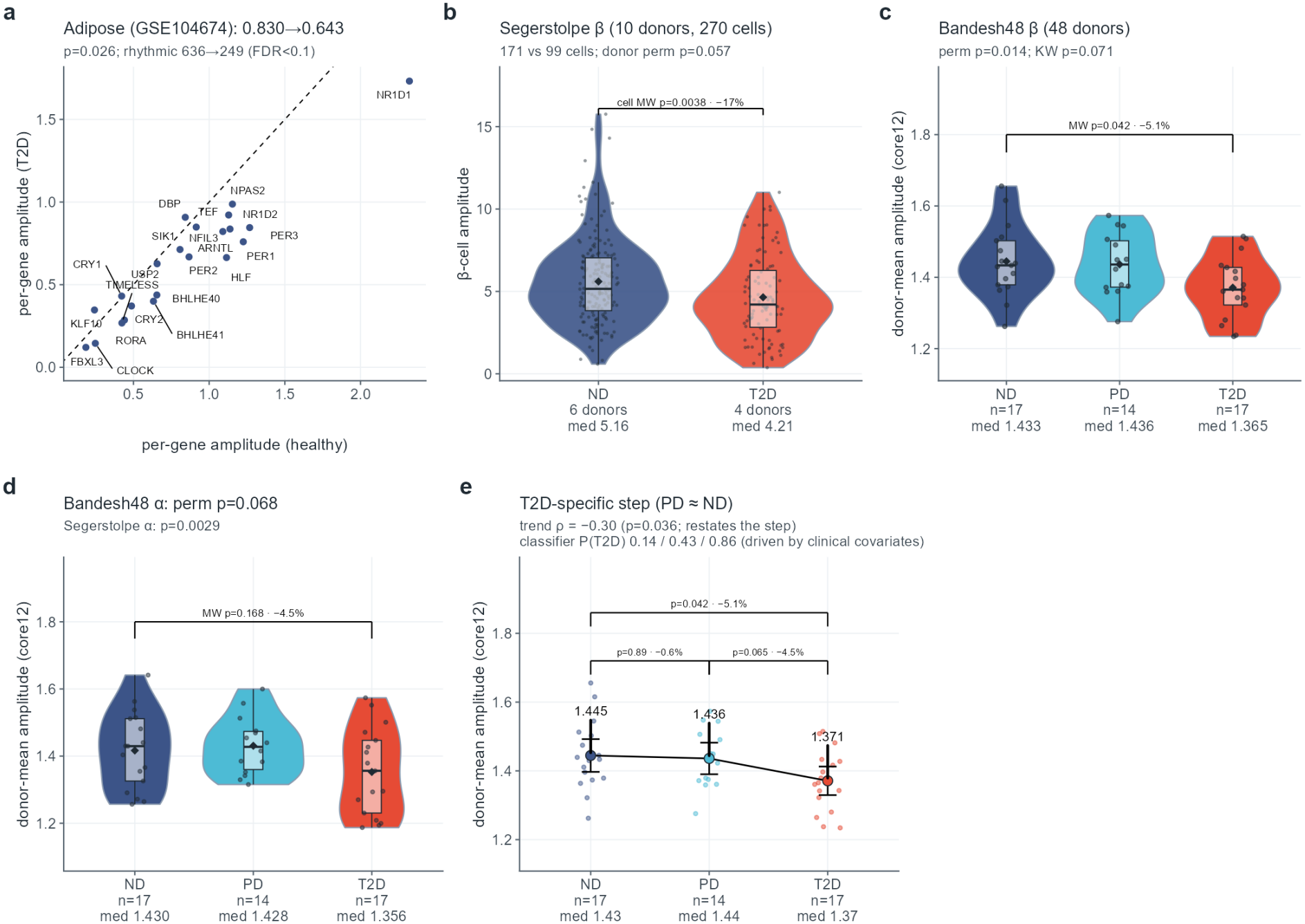
Reduced oscillator strength in T2D across cohorts. a, Human subcutaneous adipose tissue (GSE104674, 6 ND / 6 T2D x 4 times): per-gene cosinor amplitude, T2D vs healthy (dashed line = identity); aggregate amplitude 0.830 to 0.643 (Mann-Whitney p=0.026); rhythmic transcripts at FDR<0.1: 636 vs 249. b, Segerstolpe islet beta cells (10 donors, 270 cells; 171 vs 99 cells): cell-level amplitudes ND 5.60 vs T2D 4.65 (Mann-Whitney p=0.0038; -17%; depth-residualized p=0.0078); donor-level exact permutation p=0.057 (C(10,4)=210); violins with box plots and individual cells; medians 5.16 vs 4.21. c, 48-donor islet atlas beta cells (83,496 cells; 17 ND / 14 prediabetic / 17 T2D): donor-mean amplitudes ND 1.445 / PD 1.436 / T2D 1.371 (Mann-Whitney p=0.042; 10,000-permutation p=0.014; -5.1%; Kruskal-Wallis p=0.071); medians 1.433 / 1.436 / 1.365; reference-calibrated orthonormalised template (Methods). d, Bandesh48 alpha cells (n=17/14/17): donor-mean amplitudes ND 1.417 / T2D 1.353 (Mann-Whitney p=0.168; -4.5%; permutation p=0.068); Segerstolpe alpha cells replicate the direction (p=0.0029). e, Beta-cell amplitude across ND, PD and T2D donors: donor points, group mean +/- 95% CI; a T2D-specific step (ND 1.445 vs PD 1.436, -0.6%, p=0.89; PD vs T2D 1.371, -4.5%, p=0.065; ND vs T2D, -5.1%, p=0.042); trend rho=-0.30 (p=0.036) restates the same step; classifier P(T2D)=0.14 / 0.43 / 0.86 is driven by the clinical covariates (BMI/HbA1c), not by amplitude (Supplementary Note 2). Statistics: Mann-Whitney, exact/random permutation, Kruskal-Wallis; unit = donor throughout. The four-dataset meta-analysis (Hedges’ g) is shown in Fig. 6a and Table 2.

### 4. Reduced single-cell clock amplitude in T2D islets across cohorts

Applying the amplitude score to human islet single-cell data, in the Segerstolpe Smart-seq2 cohort (5; 10 donors: 6 ND, 4 T2D; 270 β cells) T2D β cells had lower amplitude than ND β cells (5.60 vs 4.65, cell-level MW p=0.0038; p=0.0078 after depth residualization); at donor level the difference was directionally consistent (exact permutation over C(10,4)=210 relabelings, p=0.057, two-sided), and α cells replicated the direction (3.62 vs 3.45, p=0.0029) (Fig. 2b). In the 48-donor islet atlas (6; 83,496 β cells after QC from 17 ND / 14 prediabetic / 17 T2D donors, 10x, 14-day culture; cohort details in Table 1), the core-12-gene panel gave donor-mean amplitudes of 1.445 (ND) vs 1.371 (T2D), donor-level MW p=0.042 and permutation p=0.014 (reference-calibrated, orthonormalised template; Methods), with prediabetic donors indistinguishable from non-diabetic donors (1.436; −0.6%, p=0.89; Kruskal–Wallis p=0.071) — a T2D-specific step rather than a continuous dose gradient (Fig. 2c). α cells showed the same direction (1.417 vs 1.353, −4.5%; MW p=0.168; permutation p=0.068; Fig. 2d). In the Camunas-Soler patch-seq cohort (Camunas-Soler et al. (8); n=38 donors with β cells: 23 ND / 15 T2D), the donor-level difference was null (Hedges’ g = 0.00, p = 0.49; Fig. 6a, Table 2, Supplementary Table S3) — retained without trimming in the pooled analysis below.

**Table 1:** Datasets contributing to the cross-cohort meta-analysis (donor-level T2D vs ND clock amplitude). Accessions: Bandesh48 = cellxgene faacd98e (beta), bf1557d3 (alpha), 480481e3 (delta); Segerstolpe = E-MTAB-5061; Camunas-Soler = GSE124742; adipose = GSE104674.

| **Cohort** | **Tissue / cells** | **Platform** | **ND** | **T2D** | **Hedges' g** | **p (one-sided)** |
|---|---|---|---|---|---|---|
| Bandesh48 beta | islet beta cells | 10x, 14-d culture | 17 | 17 | 0.77 | 0.014 |
| Bandesh48 alpha | islet alpha cells | 10x | 17 | 17 | 0.51 | 0.069 |
| Bandesh48 delta | islet delta cells | 10x | 17 | 17 | 0.42 | 0.111 |
| Segerstolpe | islet beta cells | Smart-seq2 | 6 | 4 | 1.42 | 0.012 |
| Camunas-Soler | islet beta cells (patch-seq) | Smart-seq | 23 | 15 | 0.00 | 0.495 |
| GSE104674 | subcutaneous adipose (4 ZT) | bulk RNA-seq | 6 | 6 | 1.51 | 0.012 |

**Table 2:**
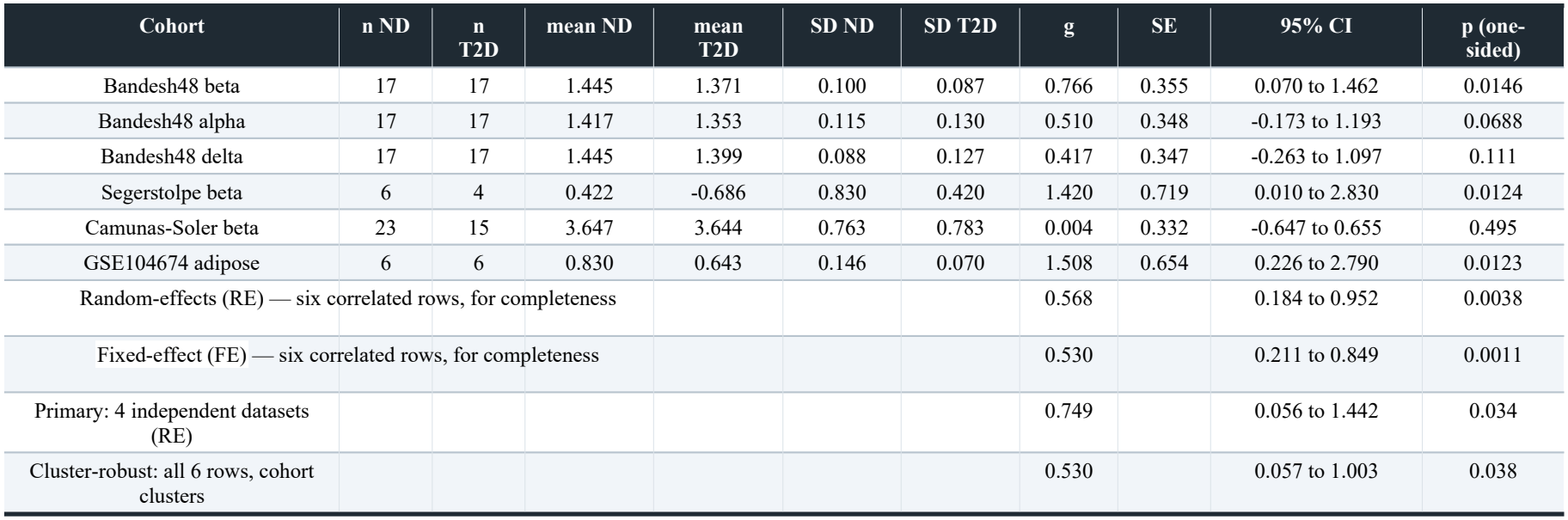
Cross-cohort meta-analysis of donor-level clock amplitude (Hedges’ g; positive = lower in T2D). n per cohort as in Table 1. The primary model pools the four donor-independent datasets (Bandesh48 beta, Segerstolpe beta, Camunas-Soler beta, adipose); the Bandesh48 alpha and delta rows share donors with the beta row and are shown as sensitivity only, summarised by the cluster-robust row (cohorts as clusters, t-test on 3 df). g and CI from the random/fixed-effects models; p one-sided except the pooled rows (two-sided).

Cell-type-resolved atlas and cross-cell-type coupling. Extending the framework to the full endocrine complement of the 48-donor atlas — the first cell-type-resolved clock-amplitude atlas of human islets — donor-level amplitudes were reduced in T2D not only in β cells but also in α (−4.5%; MW p=0.168; permutation p=0.068) and δ (−3.2%; MW p=0.091; permutation p=0.108) cells, with no ND–PD difference in any cell type (Fig. 6b, Table 3). Permutation is the pre-specified primary inference; the Mann–Whitney and permutation tests use different statistics (rank-based versus the exact null of the donor-mean difference), which explains their slightly different p values. Cross-cell-type coupling was not robustly established after reference calibration: β–δ donor amplitudes correlated at r=0.21 (p=0.16) in the 48-donor atlas and r=0.43 (p=0.066) in independent HPAP ND donors (n=19) — directionally consistent but inconclusive; the stronger coupling seen under the earlier mixed-scale calibration (r=0.48, p=5.6e-4) was an artifact of that calibration (Supplementary Note 2) (Fig. 6c). By contrast, the β–α coupling observed within the 48-donor atlas (ND r=0.645, p=0.005) was not present in HPAP ND donors (r=+0.06, p=0.82) and is reported as a cohort-specific observation (Supplementary Note 2, Fig. S9).

**Table 3:** Cell-type-resolved clock amplitude in the 48-donor atlas (beta/alpha/delta). MW = Mann-Whitney; Perm = 10,000 donor-label permutations; trend = Spearman across ND->PD->T2D.

| **Cell type** | **ND mean (SD)** | **PD mean (SD)** | **T2D mean (SD)** | **T2D-ND diff (%)** | **MW p** | **Perm p** | **Cohen d** | **Trend rho (p)** |
|---|---|---|---|---|---|---|---|---|
| beta | 1.445 (0.100) | 1.436 (0.088) | 1.371 (0.087) | -5.1% | 0.0421 | 0.014 | -0.78 | -0.30 (0.0358) |
| alpha | 1.417 (0.115) | 1.431 (0.087) | 1.353 (0.130) | -4.5% | 0.168 | 0.0675 | -0.52 | -0.21 (0.157) |
| delta | 1.445 (0.088) | 1.482 (0.134) | 1.399 (0.127) | -3.2% | 0.0915 | 0.108 | -0.43 | -0.24 (0.0986) |

Subcluster resolution. To test whether the T2D amplitude reduction reflects the known compositional shift of β-cell subpopulations (Bandesh et al. (6): loss of the insulin-secreting cluster, expansion of a senescent cluster) rather than a cell-autonomous change, we stratified the 48-donor atlas by its eight β-cell clusters (C0–C7; identities verified against the original annotation by marker expression). The donor-level T2D−ND amplitude difference spanned most clusters: C2 (d=−0.66, permutation p=0.033), C0 (d=−0.51, p=0.073), C1 (d=−0.51, p=0.075), C5 (d=−0.52, p=0.073) and C6 (d=−0.37, p=0.142), while C3 was not significantly different (d=−0.32, p=0.176); the CD63hi/GSIS-enhanced cluster C4 was instead higher in T2D (d=+0.67, p=0.026) and C7 showed a nominal increase (d=+0.38, p=0.138) (Fig. S8). This subcluster analysis is exploratory: with eight clusters tested, no cluster survives correction for multiple testing (minimum Benjamini-Hochberg q=0.12; Bonferroni threshold 0.00625), and per-cluster q values are given in Supplementary Note 2. The C4 increase was not driven by a single gene but by a mixture of template-aligned changes (largest per-gene z-score differences, T2D−ND: PER2 −0.12, DBP −0.08, NPAS2 +0.07, NR1D1 +0.04; Supplementary Note 2) — a pattern we interpret, speculatively, as retained clock amplitude in the β-cell state that preserves secretory capacity; this remains hypothesis-generating. Consistent with the published compositional shift, the mature secretory cluster C0 declined from 24.8% to 14.5% of β cells (ND->T2D; donor-level ρ=−0.43 vs HbA1c, p=0.002) while the senescent cluster C6 expanded from 6.4% to 19.6% (ρ=+0.47, p=6.7e-4). A two-component decomposition attributed ∼80% of the overall ND->T2D amplitude difference to reduced per-cell amplitude within clusters (cell state, −0.049) and ∼20% to the compositional shift (−0.010) (Fig. 6d); the C4 increase is within-state-layer heterogeneity and does not overturn the state-dominated decomposition. The damping is therefore predominantly cell-autonomous — a clock-amplitude layer that the original atlas did not measure.

Cross-cohort meta-analysis. To convert the multi-cohort evidence into a single quantitative conclusion, we performed a donor-level meta-analysis of the T2D−ND amplitude difference. Because the β, α and δ rows of the 48-donor atlas derive from the same 48 donors, the primary model pooled the four donor-independent datasets — Bandesh48 β cells (core12), Segerstolpe β cells (depth-residualized), Camunas-Soler β cells and the GSE104674 adipose time course (Fig. 6a, Table 2) — with a DerSimonian–Laird random-effects model: g=0.749 (95% CI 0.056–1.442, p=0.034, I²=55.0%) (fixed-effect 0.582; Stouffer Z=3.34, p=4.2e-4). Hedges’ g is unit-free, so pooling the bulk cosinor amplitude with the template-derived single-cell amplitude is statistically well-defined; measurement-type heterogeneity is reflected in I² and was probed by leave-one-dataset-out (p=0.0004–0.14) and by excluding the bulk arm (g=0.570, p=0.12). As a sensitivity that retains the correlated α and δ rows with cohorts as clusters, a cluster-robust inverse-variance model gave g=0.530 (95% CI 0.057–1.003, p=0.038); the uncorrected six-row model gave g=0.568 (0.184–0.952, p=0.0038, I²=26.8%), whose confidence intervals are anticonservatively narrow. All effect estimates were directionally consistent with damping in T2D (Hedges’ g 0.00–1.51); the patch-seq cohort contributed a null estimate that was retained without trimming.

### 5. Robustness, specificity and sensitivity

The disease effect was independent of measured confounders: at donor level, amplitude did not correlate with age (Segerstolpe r=−0.176, p=0.63), BMI (r=−0.406, p=0.244; Bandesh48 r=−0.097, p=0.51), HbA1c (Bandesh48 r=−0.216, p=0.14) or sequencing depth (Segerstolpe r=−0.04; Bandesh48 r=−0.297, p=0.040), and survived depth residualization at donor level (permutation p=0.013) and in all cohorts (Fig. 3a–c). Panel × platform sensitivity was systematic: in Smart-seq2 data both the 12- and 24-gene panels were significant (p=0.0021 / 0.0038), whereas in 10x droplet data only the core-12 panel retained significance (p=0.042 vs 0.449), consistent with noisy, low-capture extended clock genes in droplet data (Fig. 3e). The persistence of the effect after 14 days of culture argues against acute culture artifacts. The effect was also independent of donor sex: amplitude did not differ by sex (rho=-0.019, p=0.92), the T2D reduction persisted within sex (male -4.6%, p=0.28; female -6.1%, p=0.073) and after sex adjustment (OLS, T2D p=0.031); in the Segerstolpe cohort all six non-diabetic donors were female, a cohort property noted for completeness (Supplementary Note 2). Method independence. The disease direction replicates under two independent probabilistic phase models on the same 4,080-cell subset: Tempo (donor-level permutation p=0.036; per-cell agreement r=0.379, p<1e-130; Fig. 3f) and scRITMO (NB-posterior concentration; donor permutation p=0.026; per-cell agreement r=0.509; Fig. 3g) — both despite weak absolute clock signal in cultured droplet cells. Confounder robustness. The effect was essentially unchanged after residualizing amplitude on cell-cycle (43-gene score, r=0.019 with amplitude), stress (12-gene score, r=0.075) and depth (donor-level permutation p=0.026 on the reference-calibrated score); depth residualisation alone gave p=0.013, and the raw and depth-residualised nulls are shown in Fig. 3d. A donor-level classification check confirms amplitude is not a diagnostic proxy (LOOCV AUC 0.28 for amplitude+GLP1R vs 1.00 for HbA1c/BMI). Combined-model predicted probabilities place prediabetic donors between ND (0.14) and T2D (0.86) (P(T2D)=0.43), but this ordering is driven by the clinical covariates (BMI/HbA1c), not by amplitude — consistent with the T2D-specific step of the amplitude itself (Supplementary Note 2). Genetic convergence. T2D GWAS signal (15; DIAMANTE) does not map preferentially onto core clock genes (window permutation p=0.32) or human-islet cycling genes (p=1.0), while known T2D effector genes strongly do (p=0.012; pipeline positive control); and a two-sample Mendelian randomization of chronotype on T2D (14) is dominated by directional pleiotropy (Egger intercept p<1e-240) (Fig. S2–S3). Together these indicate that clock damping in T2D is best understood as an acquired, functional alteration of β-cell state rather than direct genetic risk at clock loci.

**Figure 3:**
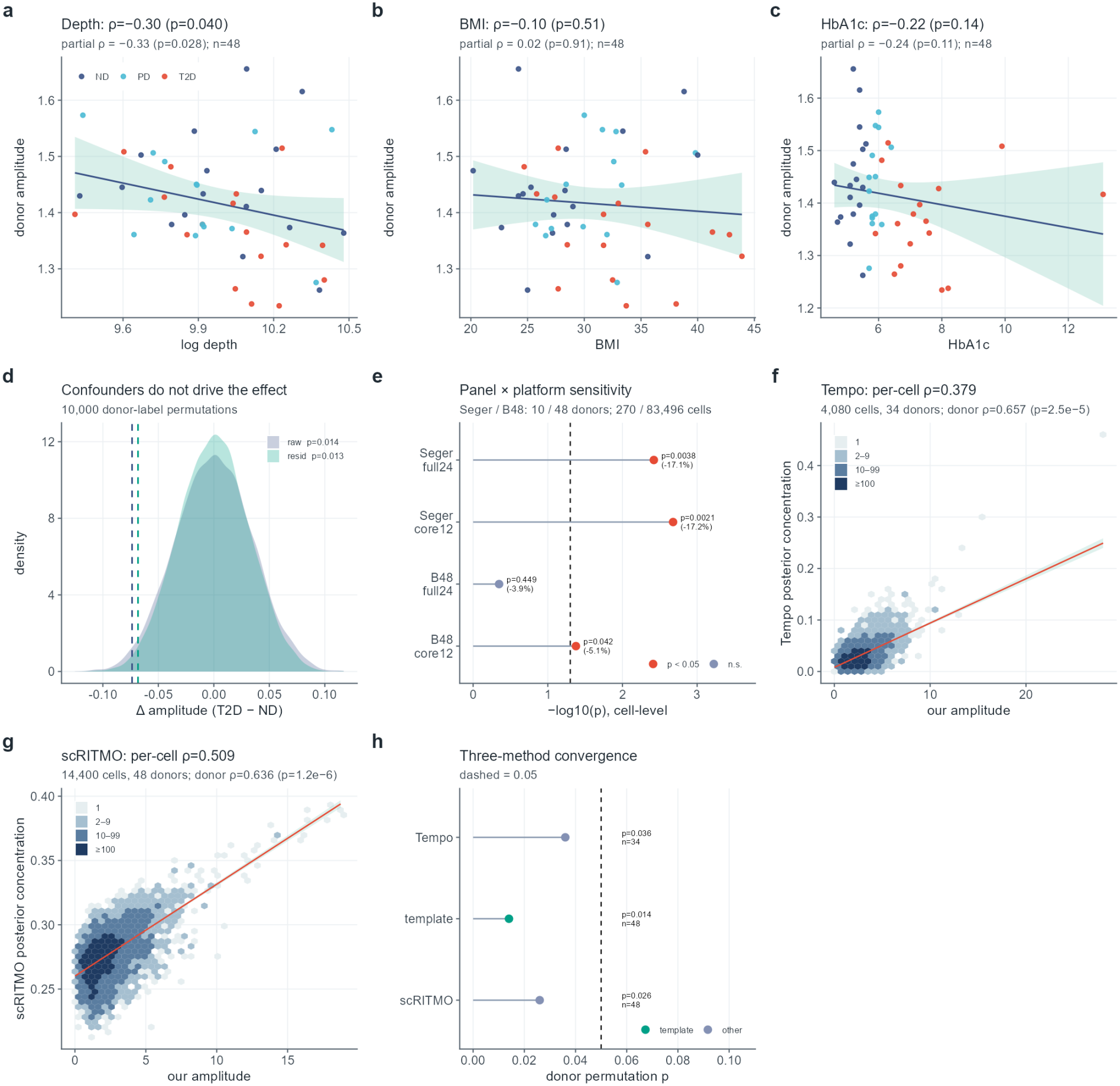
Robustness, specificity and method independence. a. Depth dependence: donor-mean amplitude vs log(1 + total counts) (Spearman ρ=−0.30, p=0.040; partial ρ adjusting for group −0.31, p=0.036; n=48 donors); line = OLS fit, band = 95% CI. Points = donors coloured by group (ND navy, PD cyan, T2D red). b. BMI: ρ=−0.10 (p=0.51); partial ρ|group 0.01 (p=0.92); n=48. c. HbA1c: ρ=−0.22 (p=0.14); partial ρ|group 0.18 (p=0.22); n=48. d. Confounder robustness: 10,000 donor-label permutations (null densities) of the T2D−ND amplitude difference, raw and after depth residualisation (rank residual of donor amplitude on donor depth); dashed = observed Δ; p 0.014 (raw) vs 0.013 (depth-resid). e. Panel × platform sensitivity: −log10 cell-level p for the core-12 and full-24 panels in Smart-seq2 (Segerstolpe, 10 donors) and 10x droplet (Bandesh48, 48 donors; 270 / 83,496 cells); labels = p and mean change (Segerstolpe −17.2% / −17.1%; Bandesh48 −5.1% / −3.9%); point colour = p<0.05 vs n.s.; dashed line = p 0.05. f. Tempo per-cell agreement (4,080 cells, 34 donors): per-cell ρ=0.379, p=3.8e−139; donor-level ρ=0.657 (p=2.5e−5); hex = cells per bin (1 / 2–9 / 10–99 / ≥100); line = linear fit (95% CI band). g. scRITMO per-cell agreement (14,400 cells, 48 donors): per-cell ρ=0.509, p<1e−300; donor-level ρ=0.636 (p=1.2e−6); same conventions. h. Three-method convergence: donor-label permutation p for the template (0.014), Tempo (0.036) and scRITMO (0.026), with n donors 48 / 34 / 48; point colour = template vs other methods; dashed line = 0.05.

### 6. A cross-tissue phase reference in a diurnal primate

To place endocrine clocks in a whole-organism context, we mapped clock-gene amplitude and acrophase across 60 baboon tissues sampled every 2 h over 24 h (Mure et al. (12)). Clock-gene amplitude was highest in pancreas (1.010), adipose (1.001), adrenal cortex (0.928), liver (0.897), adrenal medulla (0.871) and thyroid (0.870) (Fig. 4a) — endocrine organs dominate the top of the amplitude ranking, making disease-related damping in endocrine tissues especially consequential. The composite clock-gene acrophase (circular mean across the 22 clock genes) varied systematically by tissue — thyroid 4.3 h, pancreas 2.6 h, SCN 7.7 h, pituitary 11.5 h, adrenal medulla 19.3 h, adipose 19.8 h, adrenal cortex 21.2 h, liver 21.6 h (Fig. 4b) — and the clock-gene acrophase distribution of each tissue (stacked rose; 22 genes, core clock vs clock-associated) resolved the sequential acrophase ordering (DBP/PER -> NR1D1/2, ARNTL) (Fig. 4c). The composite 24-h waveform (mean z-score, cosinor fit) gave a peak phase and amplitude per tissue (R² from 0.73 in thyroid to 0.06 in pituitary; Fig. S5); per-gene phase–amplitude wheels in pancreas and white adipose tissue (Fig. S6) place individual gene amplitudes on the wheel. Together these provide a diurnal-primate tissue-phase reference against which disease-associated damping can be interpreted.

**Figure 4:**
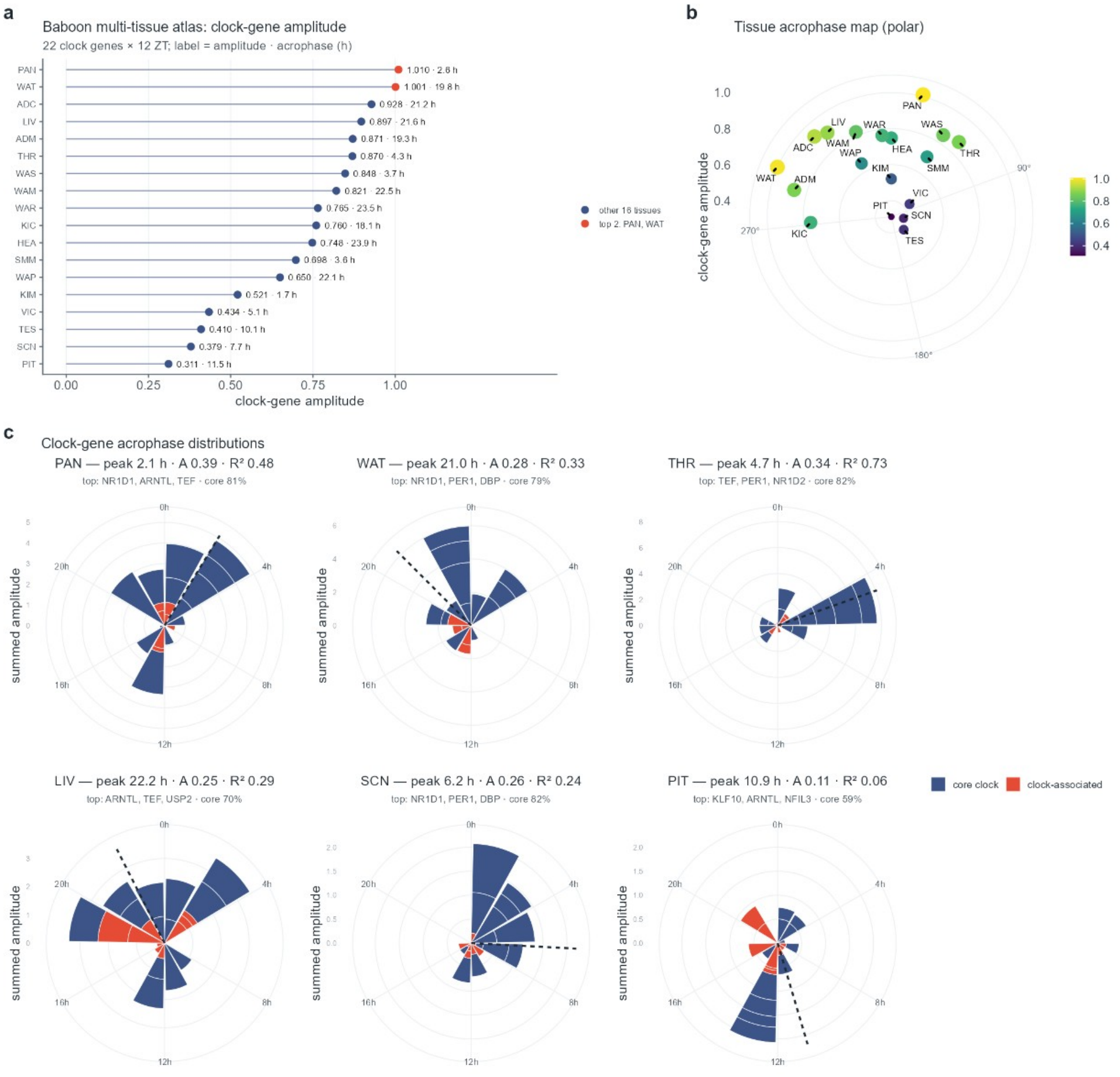
A cross-tissue phase reference in a diurnal primate. a. Clock-gene amplitude ranking across 18 baboon tissues (22 clock genes, 12 ZT timepoints each; top: pancreas 1.010, adipose 1.001, adrenal cortex 0.928, liver 0.897, adrenal medulla 0.871, thyroid 0.870). Each label = amplitude · composite acrophase (h); top 2 (PAN, WAT) highlighted. b. Polar tissue acrophase map (all 18 tissues labelled): angle = composite clock-gene acrophase (circular mean across the 22 clock genes; thyroid 4.3 h, pancreas 2.6 h, SCN 7.7 h, pituitary 11.5 h, adrenal medulla 19.3 h, adipose 19.8 h, adrenal cortex 21.2 h, liver 21.6 h); point size/colour = clock-gene amplitude. c. Clock-gene acrophase distributions for six tissues (PAN, WAT, THR, LIV, SCN, PIT): stacked rose histograms of the 22 clock genes’ cosinor acrophases (2-h bins; bar = summed cosinor amplitude; navy = core clock, vermillion = clock-associated); dashed radius = composite acrophase; panel title gives the composite peak phase, amplitude and cosinor R²; subtitle gives the top-3 genes by amplitude and the core-clock share of summed amplitude. 18-tissue composite waveforms in Fig. S5; per-gene phase–amplitude wheels in Fig. S6.

### 7. Incretin signaling couples to the islet clock machinery

To test whether the incretin pathway — the principal pharmacological axis in T2D — engages the islet clock, we reanalyzed bulk RNA-seq of human islet grafts treated with exendin-4 (Ex4), Ex4+forskolin (Ex4+FK) or PBS (GSE100660, n=3 each; Supplementary Table S6). Ex4+FK nominally altered 9/24 clock genes (the 24-gene panel was pre-specified; none of the nominal effects survived Benjamini–Hochberg correction, minimum q=0.081): upregulating NR1D1 (+1.09 log2FC, p=0.022), NR1D2 (+0.83, p=0.029), DBP (+0.79, p=0.026), HLF (+0.49, p=0.030), USP2 (+0.30, p=0.031) and downregulating CRY1 (−0.57, p=0.015), NPAS2 (−0.44, p=0.004), NFIL3 (−0.34, p=0.008) and CLOCK (−0.17, p=0.047); Ex4 alone affected 4/24 genes (SIK1 +1.00, p=0.021; CRY1, BHLHE41, NFIL3), consistent with a cAMP dose–response (Fig. 5a–b). The direction — REV-ERB/DBP/HLF up, CRY/NFIL3 down — is consistent with GLP-1-mediated synchronization of β-cell clocks (13) and supports a bidirectional incretin–clock axis relevant to dosing-time pharmacology (Fig. 5c). Consistent with this axis in situ, GLP1R-expressing β cells tended toward higher amplitude at the cell level, but this association did not survive donor-level aggregation (donor-level Spearman r=0.182, p=0.216; T2D donors r=0.230, p=0.374). We therefore interpret the GLP1R–amplitude association as exploratory, possibly reflecting shared β-cell health covariance rather than causality.

**Figure 5:**
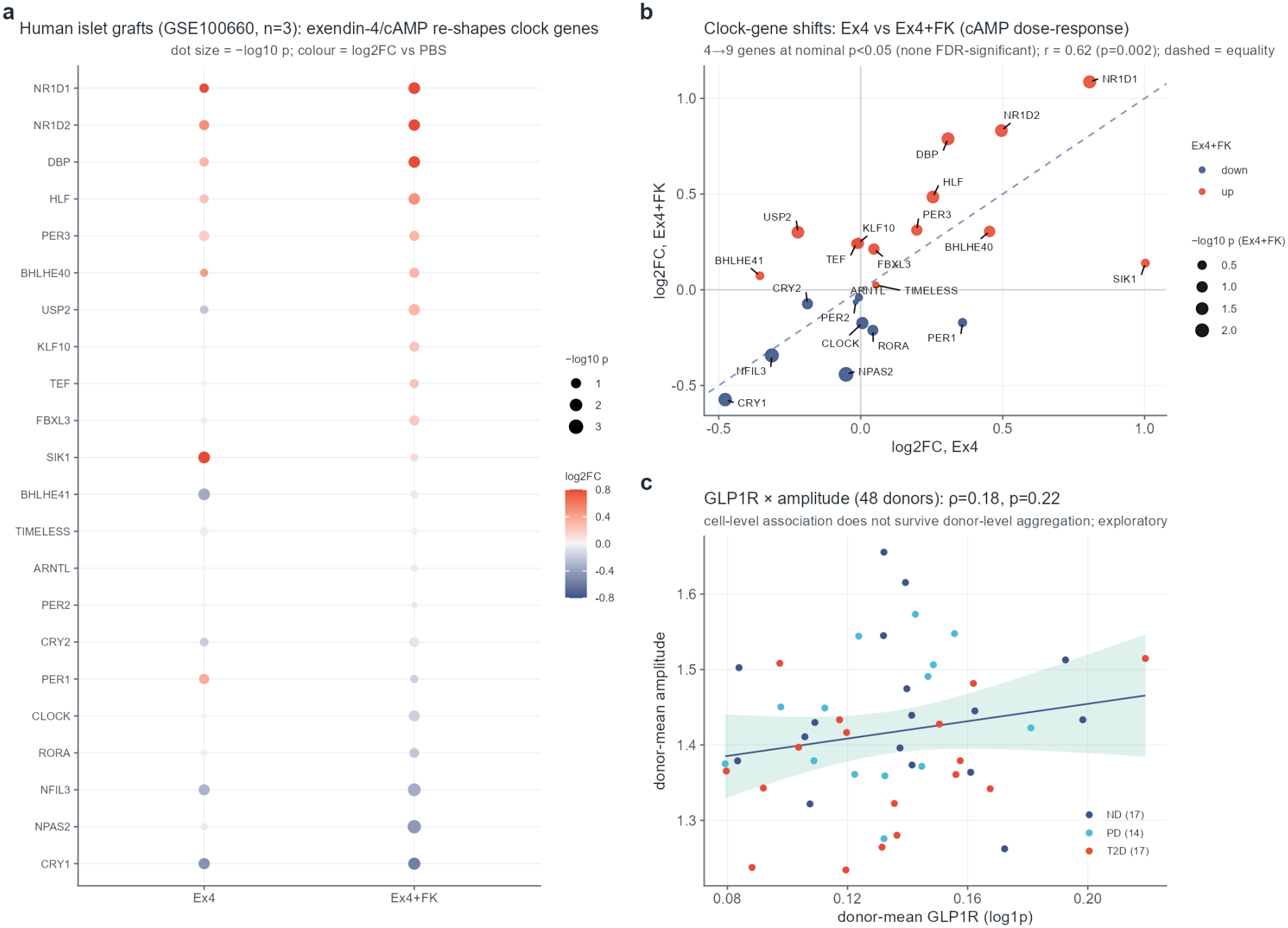
Incretin signaling engages the islet clock. a. Dot plot of 22 clock genes in human islet grafts treated with exendin-4 (Ex4), exendin-4+forskolin (Ex4+FK) or PBS (GSE100660, n=3): colour = log2FC vs PBS (navy down, vermillion up); dot size = −log10 p. Up: NR1D1 (+0.81/+1.09), NR1D2 (+0.50/+0.83), DBP (+0.31/+0.79), HLF (+0.25/+0.49), SIK1 (+1.00, Ex4), USP2 (+0.30, Ex4+FK); down: CRY1 (−0.48/−0.57), NPAS2 (−0.44), NFIL3 (−0.31/−0.34), CLOCK (−0.17). b. Ex4 vs Ex4+FK effect-size scatter: x = log2FC Ex4, y = log2FC Ex4+FK; dashed line = equal effect; colour = direction at Ex4+FK (vermillion up, navy down); dot size = −log10 p (Ex4+FK); Pearson r=0.62 (p=0.002); 4/22 -> 9/22 genes at nominal p<0.05 (none surviving BH-FDR; cAMP dose-response). c. GLP1R × amplitude in the 48-donor atlas (ND 17 / PD 14 / T2D 17): donor-level ρ=0.18 (p=0.22; not significant); the strong cell-level association does not survive donor-level aggregation; line = OLS fit with 95% CI — interpreted as shared β-cell-health covariance, exploratory only.

**Figure 6:**
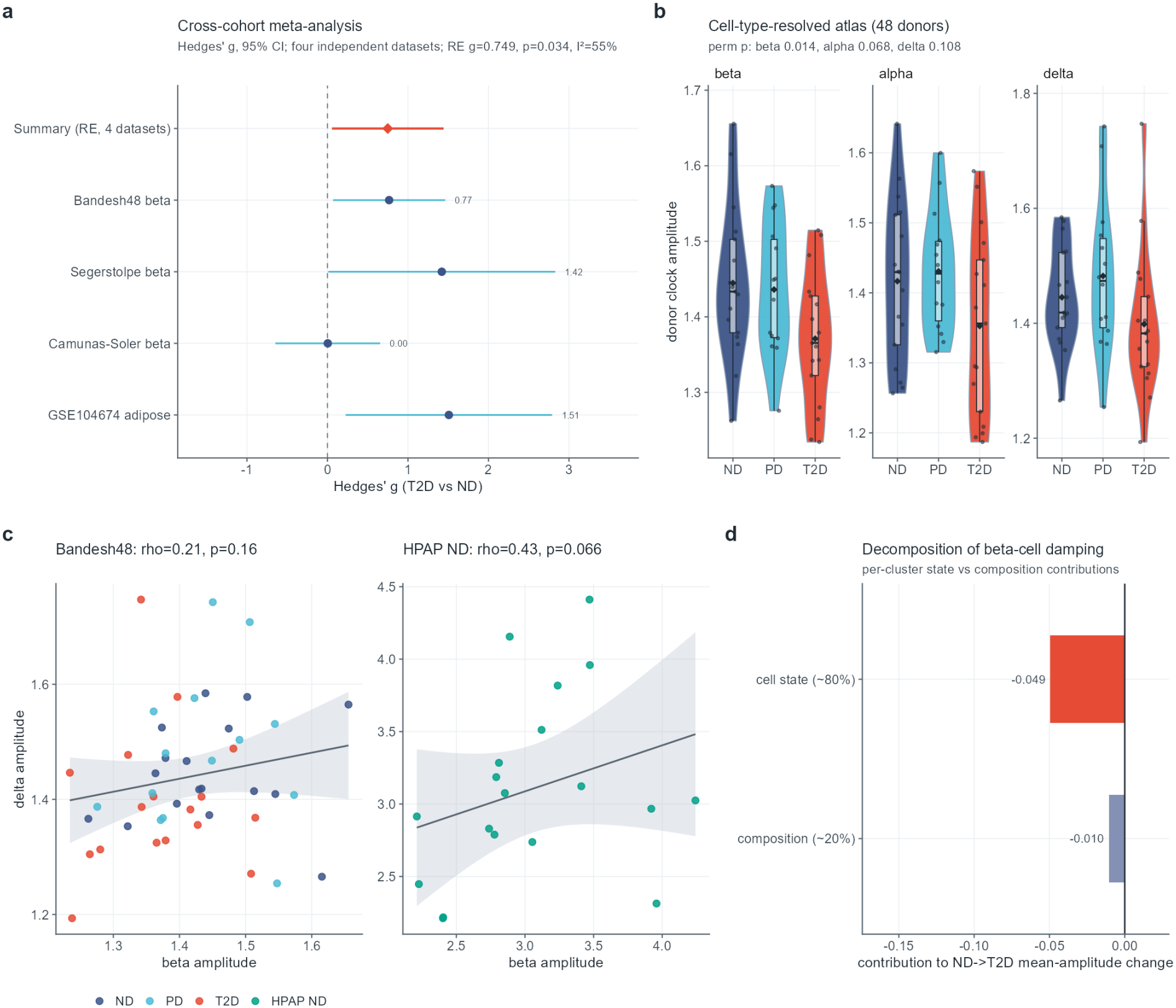
Cross-cohort meta-analysis, cell-type-resolved atlas, coupling and decomposition. a, Forest plot of donor-level T2D vs ND clock-amplitude differences (Hedges’ g with 95% CI) across the four donor-independent datasets: Bandesh48 beta cells, Segerstolpe beta cells, Camunas-Soler beta cells and GSE104674 adipose tissue; diamond, random-effects summary (g=0.749, 95% CI 0.056-1.442, p=0.034, I²=55.0%). The correlated alpha and delta rows of the 48-donor atlas were excluded from the primary model; a cluster-robust sensitivity retaining them gives g=0.530 (0.057-1.003, p=0.038; Table 2). b, Donor-level clock amplitude in beta, alpha and delta cells of the 48-donor atlas (ND 17 / PD 14 / T2D 17 donors); violins with box plots and individual donors; black diamonds = group means; permutation p: beta 0.014, alpha 0.068, delta 0.108 (beta significant; alpha/delta directionally consistent). c, Beta-delta amplitude correlation across donors: Bandesh48 (n=48; r=0.21, p=0.16) and HPAP ND donors (n=19; r=0.43, p=0.066) - directionally consistent but inconclusive after reference calibration; lines, OLS fit with 95% CI. d, Two-component decomposition of the ND->T2D beta-cell amplitude difference: within-cluster cell-state change (state, -0.049, ∼82%) and subcluster composition (−0.010, ∼18%).

### 8. Exploratory analyses (reported in full)

T1D: in the HPAP 24-donor cohort (11; β cells from 23 donors including 4 with T1D), surviving β cells were too sparse for inference (290 cells across the 4 T1D donors); no significant differences were observed in β, α or δ cells (all n.s.; Fig. S4, Supplementary Table S4), and the T1D arm is underpowered and reported as inconclusive. Aging: in the Enge pancreas cohort (8 donors, 1–54 y), amplitude showed no donor-level age association (r=0.21, p=0.61) (Supplementary Table S5). Both are reported as inconclusive.

## Discussion

We have shown that a simple template-projection measure of per-cell oscillator strength reproduces known temporal structure, tracks genetic clock ablation, and converges with two independent probabilistic models - and that, so measured, clock amplitude is reduced in human T2D across four independent datasets spanning beta islet cells and adipose tissue (pooled effect g = 0.749, 95% CI 0.056-1.442, p = 0.034), with directionally consistent reductions in alpha and delta cells (cluster-robust pooled g = 0.530, p = 0.038). To our knowledge, this is the first cell-type-resolved clock-amplitude atlas of human pancreatic islets and the first cross-cohort meta-analysis of single-cell clock amplitude in diabetes. The effect cannot be explained by age, BMI, HbA1c or sequencing depth, and it survives 14 days of culture, arguing against acute technical artifacts.

Because per-cell amplitude and population phase coherence are jointly unidentifiable from snapshot marginals (Supplementary Note 1), we asked whether the lower T2D score could reflect reduced phase coherence rather than amplitude. Three independent arguments attribute the deficit to amplitude. First, the reference-calibrated score uses an orthonormalised template fitted on non-diabetic cells, so each cell’s projection is approximately rotation-invariant: in the harmonic model, changing the population phase distribution alone leaves the score unchanged (Proposition 2); phase-distribution equalisation, which reweights cells across depth-correlated phase bins, attenuated the estimate to -2.7% (p=0.24) and is reported as a conservative bound (Supplementary Note 2). Second, under the harmonic model the amplitude-coherence family bounds the coherence contribution quantitatively: the observed phase-concentration difference (kappa 0.48 vs 0.38, p=0.35) corresponds to at most a 1.1% amplitude change, and even complete desynchronisation (kappa to 0) is bounded at 3.0%, against the observed 5.1% (donor permutation p=0.014); per-gene marginal variances were essentially unchanged in T2D cells (ratio 0.97), a corroborative rather than decisive argument given the noise floor (Supplementary Note 1). Third, the four-time-point adipose cosinor, which involves no snapshot degeneracy, independently shows 22.6% lower aggregate amplitude in T2D (p=0.026). The template itself was stable to leave-one-donor-out refitting (17 folds; donor amplitudes correlated at Spearman rho 0.92-0.98), and the ND-T2D difference remained between -4.7% and -5.5% in every fold.

Two genetic observations frame the interpretation. First, T2D risk loci do not map preferentially onto core clock or islet cycling genes (while known effector genes do, validating the pipeline), and second, a two-sample Mendelian randomization of chronotype on T2D is dominated by directional pleiotropy (Egger intercept p<1e-240). Together these indicate that clock dampening in T2D is best understood as an acquired, functional alteration of islet-cell state rather than direct genetic risk at clock loci.

The incretin axis provides a translational thread. Exendin-4/cAMP upregulates REV-ERB/DBP/HLF in human islets at nominal significance only (n=3 per group; none of the nominal effects survives Benjamini-Hochberg correction), and a GLP1R-amplitude association that is strong at the cell level does not survive donor-level aggregation (r=0.18, p=0.22). We therefore present the incretin-clock axis as exploratory and hypothesis-generating rather than established, while noting that the bidirectional coupling between the dominant T2D drug class and the islet clock motivates dosing-time considerations in incretin therapy - a testable chronopharmacological hypothesis.

Limitations include the reliance on public, mostly cultured islet material without absolute phase; the underpowered T1D arm; the negative spatial spot-level extension; the exploratory n=3 incretin perturbation; and the inconclusive cross-cell-type coupling after reference calibration (Bandesh48 r=0.21, p=0.16; HPAP ND r=0.43, p=0.066). We report all of these transparently, including negative internal replications: a UPR/ER-stress amplitude association and a beta-alpha coupling erosion observed in the discovery atlas were not reproduced in independent cohorts and are reported as cohort-specific (Supplementary Note 2). Refining the calibration to a reference-standardised, orthonormalised template changed two secondary claims - the beta-delta coupling (r=0.48, p=5.6e-4) disappeared (r=0.21, p=0.16), and the CD63hi subcluster C4 reversed to higher amplitude in T2D (d=+0.67, p=0.026) - while all pipeline-independent validations (Bmal1 knockout, Tempo/scRITMO convergence, the adipose cosinor and the meta-analysis direction) were unchanged; both are documented in a pipeline-version table (Supplementary Note 2). The framework itself - its code, the donor-level resource tables, and the validated noise model - is released for reuse on any snapshot single-cell atlas.

## Methods

### Data sources

Only publicly available datasets were used. Temporal validation: the mouse islet alpha/beta-cell time series GSE95156 (1; six timepoints, 24 samples) and the human islet synchronised time course GSE69889 (3; three donors x six CT timepoints, gene-level counts via recount3). Bulk disease-time phenotype: GSE104674 (7; subcutaneous adipose RNA-seq, 12 subjects x four timepoints). Single-cell disease contrasts: E-MTAB-5061 (5; human islet Smart-seq2, 3,514 cells, 10 donors); the 48-donor islet atlas (6; cellxgene collection 58e85c2f; 17 non-diabetic, 14 prediabetic, 17 T2D donors; 10x, 14-day culture; beta 99,029 cells, alpha 74,812, delta 10,770); GSE124742 (8; human islet patch-seq, 47 donors); and the HPAP 24-donor cohort (Fasolino et al. 2022, 11; T1D vs normal; exploratory). Incretin perturbation: GSE100660 (human islet grafts treated with exendin-4, exendin-4+forskolin or PBS, n=3 per condition). Cross-tissue phase reference: GSE98965 (12; baboon 60 tissues x 12 ZT). Genetic validation: GSE228389 (mouse liver and skeletal muscle, WT vs whole-body Bmal1-knockout, two ZT timepoints NF4/NF16), with GSE151338 (beta-cell-specific Bmal1-knockout) as direction reference. Spatial transcriptomics (exploratory, negative): GSE264331 (human pancreas Visium, 3 NGT + 3 T2D donors, 16 sections). Summary statistics: GCST007515 (DIAMANTE T2D GWAS; 15).

### Clock-gene panels

The core panel (core-12) comprised ARNTL, CLOCK, PER1, PER2, PER3, CRY1, CRY2, DBP, NR1D1, NR1D2, TEF and NPAS2. The extended panel (full-24) added HLF, RORA, CIART, NFIL3, BHLHE40, BHLHE41, SIK1, USP2, FBXL3, CIPC, KLF10 and TIMELESS. The core-12 panel was the primary readout for droplet (10x) data; panel-by-platform sensitivity is reported in Fig. 3e.

### Oscillator-strength (amplitude) score

For a given cell population, clock-gene expression was log1p-transformed and z-scored per gene. A circular template Z_g = a_g cos(theta) + b_g sin(theta) was fitted by alternating least squares (SVD-initialised, three iterations), and each cell was scored by the rotation- and reflection-invariant norm sqrt((Z.a)^2 + (Z.b)^2). Templates were fitted only on normoglycaemic (healthy) reference cells to prevent self-normalisation. For time-series data the same model yields a per-sample phase; circular correlation against known time quantifies recovery, and rotation plus mirror alignment gives phase RMSE.

### Amplitude-score calibration

Two calibration choices define the score used in all primary analyses. (i) Reference standardisation: each gene is log1p-transformed and standardised using the mean and standard deviation of the non-diabetic reference cells only, and the same transformation is applied to every cell, so that the template and the scoring share one scale. An earlier mixed-scale implementation - template fitted on reference-standardised data but cells scored on whole-population standardisation - is retained as a documented sensitivity (Supplementary Note 2). (ii) Orthonormalisation: the fitted template vectors (a, b) are orthonormalised by Gram-Schmidt, making the per-cell projection approximately rotation-invariant and therefore insensitive to the population phase distribution (residual template non-orthogonality before orthonormalisation, a.b/(|a||b|) = 0.03). Permutation routines are unit-tested against the uniform null (test_permutation_null.py). Template robustness was assessed by leave-one-donor-out refitting over the 17 non-diabetic donors: donor-level amplitudes correlated across folds at Spearman rho >= 0.92 (mean 0.98), and the non-diabetic vs T2D difference remained -4.7% to -5.5% (Mann-Whitney p 0.033-0.063) in every fold.

### Identifiability analysis (Supplementary Note 1)

In the snapshot harmonic model, z_cg = A_g cos(theta_c - phi_g) + e_cg, with e_cg ∼ N(0, sigma_g^2) and cell phases theta_c ∼ von Mises(0, kappa). Integrating over theta, the per-gene marginal variance is Var(z_cg) = A_g^2 gamma(kappa, phi_g) + sigma_g^2, with gamma(kappa, phi) = 1/2 + (1/2) R2(kappa) cos(2 phi) - R(kappa)^2 cos^2(phi), where R = I1(kappa)/I0(kappa) and R2 = I2(kappa)/I0(kappa). Because the data constrain only P_g = A_g^2 gamma(kappa, phi_g) + sigma_g^2, for any kappa the profile A_g(kappa) = sqrt((P_g - sigma_g^2)/gamma(kappa, phi_g)) reproduces the same marginals: per-cell amplitude and population coherence are jointly unidentifiable (Proposition 1; amplitude-coherence degeneracy). A synchronised external reference (the normoglycaemic-fitted template) breaks the degeneracy; under it the per-cell score S_c = ||(Z_c.a, Z_c.b)|| is consistent, with RMSE scaling as depth^(−1/2) (Proposition 2). The full derivation, numerical demonstration, bootstrap and power nomogram are given in Supplementary Note 1 and Figs. 1a,b and S1.

### Statistical analysis

The donor was the unit of inference throughout, avoiding cell-level pseudoreplication. Donor-mean amplitudes were compared between groups by two-sided Mann-Whitney tests; exact permutation was used as primary inference (full enumeration, C(10,4)=210, for Segerstolpe; 10,000 random donor-label splits for the 48-donor atlas). Donor-label permutation was the pre-specified primary inference for the amplitude contrasts; Mann-Whitney tests are reported alongside and differ only in test statistic (rank-based versus the exact null of the donor-mean difference), which explains minor divergence between their p values. Beta cells were the pre-specified primary cell type; alpha and delta cells are pre-specified secondary cell types. Covariate control used Spearman correlations, depth residualisation (log total counts per cell) and donor-level BMI, HbA1c and age. Panel-by-platform sensitivity compared the core-12 and full-24 panels. In adipose bulk data, per-subject cosinor amplitudes (four timepoints, omega = 2*pi/24) and a group-level cosinor with subject fixed effects (F-test, BH-FDR) were computed. Incretin responses were tested per gene by Welch t-test (3 vs 3) with log2 fold changes. Spatial analyses (supplementary) used Visium in-tissue spots and a depth-residualised section-level exact permutation (C(16,8)=12,870); an INS transcript-bleed artefact was documented.

### Meta-analysis

For each dataset, donor-level clock amplitude was compared between T2D and ND donors; the standardised mean difference (Hedges’ g, positive = lower in T2D) and its standard error were computed with small-sample correction, alongside a one-sided Welch test. Because the beta, alpha and delta rows of the 48-donor atlas derive from the same donors, the primary model pooled the four donor-independent datasets (Bandesh48 beta, Segerstolpe beta, Camunas-Soler beta, GSE104674 adipose) with a DerSimonian-Laird random-effects model; heterogeneity was assessed with Cochran’s Q and I^2, and one-sided tests were combined by Stouffer’s method. Hedges’ g is unit-free, so pooling the bulk cosinor amplitude with the template-derived single-cell amplitude is statistically well-defined, and measurement-type heterogeneity was probed by leave-one-dataset-out and by excluding the bulk arm. As a sensitivity that retains the correlated alpha and delta rows, a cluster-robust inverse-variance estimator was used with cohorts as clusters (t-test on 3 degrees of freedom). The null patch-seq cohort was retained without trimming.

### Subcluster and cell-type analyses

Bandesh beta cells were stratified by the eight original clusters (C0-C7), whose identities were verified by marker expression (C0 secretory: ABCC8-PDX1-SLC30A8-MAFA-high; C5 ER stress: DDIT3-DERL3-XBP1-MANF-high; C6 senescence: CDKN2A-CDKN2B-PLK2-B2M-high). Per-cluster donor-mean amplitudes were compared between T2D and ND donors (Mann-Whitney; 10,000 donor-label permutations; Cohen’s d). A two-component decomposition of the overall ND-to-T2D mean-amplitude difference used, per cluster c, a composition contribution (f_T2D,c - f_ND,c) x mean amplitude and a state contribution mean fraction x (m_T2D,c - m_ND,c), summed over clusters. Alpha- and delta-cell donor amplitudes were computed with the same pipeline on the cellxgene alpha and delta instances; cross-cell-type coupling was assessed as the Spearman correlation of donor-level amplitudes (Bandesh48, 48 donors; HPAP, 19 ND donors), with group-stratified correlations, 10,000 label permutations and leave-one-donor-out checks.

### Software and reproducibility

Analyses used Python 3.13 (numpy, scipy, pandas, h5py) and R 4.4.2 (ggplot2, patchwork). All analysis code, the donor-level amplitude resource table (Supplementary Table S1) and derived result tables are provided with the manuscript (see Data and code availability).

## Data and code availability

All analyses use public data: GSE95156; GSE69889 (recount3); GSE104674; E-MTAB-5061; cellxgene collections faacd98e (Bandesh beta), bf1557d3 (Bandesh alpha), 480481e3 (Bandesh delta), b984e7ba (HPAP); GSE124742; GSE98965; GSE100660; GSE146916; GWAS Catalog GCST007515/GCST007576/GCST006867. Analysis code, derived result tables and figures are archived at Zenodo (concept doi:10.5281/zenodo.25556230; v1.0: 10.5281/zenodo.25556231). Version v1.1 of the archive, containing the reference-calibrated pipeline used for the analyses reported here, is deposited with this record at posting; the v1.0 (mixed-scale) pipeline is retained in the same record for the calibration-sensitivity comparison (Supplementary Note 2). The 177-donor resource table is provided as Supplementary Table S1.

## Author contributions

M. Wang conceived the study, performed the analyses and wrote the manuscript; M. Zhang contributed cohort curation and statistical review; R. Shen contributed single-cell and marker-score analyses; Y. Wang, Y. Zhou and Y. Sun contributed to data interpretation and revision of the manuscript. All authors approved the final version. M. Wang and M. Zhang directly accessed and verified the underlying data reported in the manuscript; all authors confirm that they had full access to all the data in the study and accept responsibility to submit for publication.

## Acknowledgments

The manuscript text was drafted with the assistance of a large language model and verified by the authors. This work used public data from GEO, ArrayExpress, recount3 and CELLxGENE; we thank the data generators, in particular the Bandesh et al. 48-donor islet atlas (EMBO J 2026) and the Human Pancreas Analysis Program. The beta-MP5 preprint (bioRxiv 2026.11.23.768764) was assessed for gene-list overlap during preparation.

## References

1. Petrenko V, et al. Pancreatic alpha- and beta-cellular clocks have distinct molecular properties and impact on islet hormone secretion and gene expression. Genes Dev. 2017;31(4):383–398.

2. Pulimeno P, et al. Autonomous and self-sustained circadian oscillators displayed in human islet cells. Diabetologia. 2013;56(3):497–507.

3. Perelis M, et al. Pancreatic beta cell enhancers regulate rhythmic transcription of genes controlling insulin secretion. Science. 2015;350(6261):aac4250.

4. Petrenko V, et al. In pancreatic islets from type 2 diabetes patients, the dampened circadian oscillators lead to reduced insulin and glucagon exocytosis. Proc Natl Acad Sci U S A. 2020;117(5):2484–2495.

5. Segerstolpe A, et al. Single-cell transcriptome profiling of human pancreatic islets in health and type 2 diabetes. Cell Metab. 2016;24(4):593–607.

6. Bandesh K, et al. Deep single-cell decoding of human pancreatic islets reveals T2D beta-cell gene expression defects. EMBO J. 2026. doi:10.1038/s44318-026-00744-w (cellxgene collection 58e85c2f).

7. Stenvers DJ, et al. Diurnal rhythms in the white adipose tissue transcriptome are disturbed in obese individuals with type 2 diabetes compared with lean control individuals. Diabetologia. 2019;62(4):704–716.

8. Camunas-Soler J, et al. Patch-seq links single-cell transcriptomes to human islet dysfunction in diabetes. Cell Metab. 2020;31(5):1017–1031.e4.

9. Auerbach BJ, FitzGerald GA, Li M. Tempo: an unsupervised Bayesian algorithm for circadian phase inference in single-cell transcriptomics. Nat Commun. 2022;13(1):6580.

10. Salati A, et al. Inferring circadian phases and quantifying biological desynchrony across single-cell transcriptomes (scRitmo). bioRxiv. 2026. doi:10.64898/2026.03.30.715278.

11. Fasolino M, et al. Single-cell multi-omics analysis of human pancreatic islets reveals novel cellular states in type 1 diabetes. Nat Metab. 2022;4(2):284–299.

12. Mure LS, et al. Diurnal transcriptome atlas of a primate across major neural and peripheral tissues. Science. 2018;359(6381):eaao0318.

13. Petrenko V, Dibner C. Cell-specific resetting of mouse islet cellular clocks by glucagon, glucagon-like peptide 1 and somatostatin. Acta Physiol (Oxf). 2018;222(4):e13021.

14. Jones SE, et al. Genome-wide association analyses of chronotype in 697,828 individuals provides insights into circadian rhythms. Nat Commun. 2019;10(1):343.

15. Mahajan A, et al. Fine-mapping type 2 diabetes loci to single-variant resolution using high-density imputation and islet-specific epigenomic maps. Nat Genet. 2018;50(11):1505–1513.

16. Chen Y, et al. Donor-resolved meta-programs identify a T2D-associated beta-cell program linked to insulin secretory capacity in human islets. bioRxiv. 2026. doi:10.64898/2026.11.23.768764 (preprint; Zenodo record 24490443).

17. Talamanca L, Gobet C, Naef F. Sex-dimorphic and age-dependent organization of 24-hour gene expression rhythms in humans. Science. 2023;379(6631):478–483.

18. Purohit S, Grant GR, Brooks TG. A benchmark of unsupervised circadian phase inference methods for bulk transcriptomic data. bioRxiv. 2026. doi:10.64898/2026.10.08.757747.

