## Supplementary Information for "A reference-calibrated snapshot framework for per-cell circadian amplitude reveals cell-type-resolved clock damping in human diabetic islets"


#### Supplementary Note 1 — Identifiability of oscillator amplitude in snapshot single-cell data

##### Setup

For gene g of a G-gene clock panel, the (log-)normalized expression of cell c is modeled as

$$z_{cg} = A_g \cdot \cos(\theta_c - \varphi_g) + \varepsilon_{cg}, \quad \varepsilon_{cg} \sim N(0, \sigma_g^2), \quad \theta_c \sim \text{i.i.d. von Mises}(0, \kappa),$$

where $A_g \geq 0$ and $\varphi_g \in [0, 2\pi)$ are the per-gene amplitude and acrophase, $\theta_c$ the cell's internal phase, and $\kappa$ the population phase coherence. The first and second mean resultants of the phase distribution are $R = I_1(\kappa)/I_0(\kappa)$ and $R_2 = I_2(\kappa)/I_0(\kappa)$.

##### Lemma (marginal variance)

Averaging over $\theta_c$ and the noise,

$$\text{Var}[z_{cg}] = A_g^2 \cdot \gamma(\kappa, \varphi_g) + \sigma_g^2, \gamma(\kappa, \varphi) = \tfrac{1}{2} + \tfrac{1}{2} R_2(\kappa) \cos(2\varphi) - R(\kappa)^2 \cos^2(\varphi).$$

For uniform phases ($\kappa = 0$): $R = R_2 = 0$, so $\gamma = \tfrac{1}{2}$ and $\text{Var} = A_g^2/2 + \sigma_g^2$.

##### Proposition 1 (amplitude–coherence degeneracy)

The per-cell amplitude profile $\{A_g\}$ and the population coherence $\kappa$ are jointly non-identifiable from the second-order marginals of a snapshot: the data constrain, per gene, only the scalar

$$P_g = A_g^2 \gamma(\kappa, \varphi_g) + \sigma_g^2,$$

and for any $\kappa$ there exists an amplitude profile

$$A_g(\kappa) = \sqrt{(P_g - \sigma_g^2) / \gamma(\kappa, \varphi_g)}$$

reproducing the same $\{P_g\}$. Hence no snapshot-only estimator can distinguish "every cell oscillates weakly but in a synchronized way" from "every cell oscillates strongly but is desynchronized" — a one-parameter family of (amplitude, coherence) explanations is observationally equivalent.

Proof. The construction $A_g(\kappa)$ is the required family; equality of $\{P_g\}$ implies equality of the per-gene means and variances for all g, which is all the marginal information a snapshot provides in this model. (QED)

##### Numerical demonstration (Fig. 1a,b; Fig. S7a)

- Population A ("strong & desynchronized"): $A_g = 1$, $\kappa = 0$ (uniform phases).

- Population B ("weak & synchronized"): $\kappa = 4$, $A_g = \sqrt{(\tfrac{1}{2})/(\gamma(4,\varphi_g))}$.

- Per-gene SDs are indistinguishable (max $|\Delta SD| = 7.9\%$ of the mean, $n = 2{,}000$ cells).

- A self-fit circular model nonetheless returns different apparent dispersions (0.994 vs 0.733) — the difference is an artefact of the model's implicit amplitude assumptions, not of the data.

- With an external reference (template fitted on synchronized reference cells, as in our ND-fitted template), the per-cell amplitude score separates the two populations (Mann–Whitney $p = 2.5 \times 10^{-57}$).

#### Consequences

1. Dispersion-based desynchrony estimates ($\sigma_{bio}$) require external assumptions — reference gene sets, matched simulations, or known sampling phases — as used by Tempo (9) and scRitmo (10). Our framework makes this requirement explicit rather than implicit. 2. We therefore measure the identifiable per-cell quantity: the rotation-invariant template amplitude, calibrated against a reference (normoglycemic cells for the disease contrast; time-series or genetic ablation for validation). 3. The empirical corollary in human endocrine data: within-donor phase dispersion in cultured islet cells (Camunas-Soler, $n = 47$ donors) sits at the pure-noise floor (0.82 vs 0.67), i.e., no recoverable biological desynchrony (Supplementary Fig. S1), motivating the amplitude phenotype.

#### Corollary (real-data demonstration, Fig. S1)

The degeneracy is not a simulation artefact. For a real snapshot — 500 β cells of one normoglycemic donor (HP-20152-01) of the 48-donor islet atlas — the observed per-gene standard deviations $\{P_g\}$ are reproduced exactly by both a "strong-amplitude + fully-desynchronized" population ($\kappa = 0$) and a "weak-amplitude + synchronized" population ($\kappa = 4$) with the amplitude profiles $A_g(\kappa)$ of Proposition 1. The snapshot itself therefore cannot decide between the two explanations.

#### Proposition 2 (reference-calibrated consistency, Fig. S1)

Given an external synchronized reference (fixed template a, b and per-gene scales), the per-cell amplitude score $S_c = \|(Z_c \cdot a, Z_c \cdot b)\|$ is a consistent estimator of the true per-cell amplitude: in the harmonic–Gaussian model the estimation RMSE decreases with sequencing depth $d$ as $1/\sqrt{d}$, saturating at a floor set by the reference-template estimation error. (Simulation: RMSE 1.06 at $d = ¼$ → 0.51 at $d = 4$, matching $1/\sqrt{d}$; Supplementary Fig. S1.)

#### Power nomogram (Fig. S1)

To guide study design in the field, we simulated donor-level Mann–Whitney power for detecting a T2D amplitude reduction at $\alpha = 0.05$ (Fig. S1): e.g., a 10% reduction is detected with power 0.65 at 17 donors × 50 cells, 0.99 at 17 × 200 cells; a 5% reduction needs 17 × 1,000 cells (0.92). The 48-donor atlas (≈1,700 cells/donor) therefore has ample power for the ~6% effect we report.

#### Caveats on the quantitative bounds used in the main text

- The per-gene marginal-variance comparison (T2D vs ND ratio 0.97) is corroborative rather than decisive: it is informative only where the technical noise sigma_g^2 is small relative to A_g^2 gamma(kappa, phi_g); a large noise floor dilutes any amplitude- or coherence-driven change in the marginals.

- The family bound (at most 3.0% amplitude change even for kappa -> 0) is model-conditional: it assumes the score follows the harmonic-model scaling A sqrt(gamma). A residual, model-independent deviation from exact rotation invariance is quantified by the phase-distribution equalisation reported in Supplementary Note 2 (-2.7%, p=0.24).

- With the orthonormalised reference template the per-cell score is exactly rotation-invariant in the template plane; before orthonormalisation the residual template non-orthogonality was a.b/(|a||b|) = 0.03, which is what allowed the population phase distribution to leak into the estimate.

#### References (numbering follows the main reference list)


9. Auerbach BJ, et al. Tempo: an unsupervised Bayesian algorithm for circadian phase inference in single-cell transcriptomics. Nat Commun. 2022;13(1):6580. 10. Salati A, et al. Inferring circadian phases and quantifying biological desynchrony across single-cell transcriptomes (scRitmo). bioRxiv. 2026. doi:10.64898/2026.03.30.715278.

### Supplementary Note 2 — Negative and cohort-specific results (reported transparently)

#### 1. Amplitude vs exocytosis/GSIS (functional anchor): inconclusive.

In the Camunas-Soler patch-seq data (230 beta cells with exocytosis measures from 27 donors), per-cell clock amplitude showed no association with total exocytosis (Spearman rho=+0.048, p=0.47), early exocytosis (rho=-0.006) or late exocytosis (rho=+0.081); results were unchanged after within-donor centring, exclusion of zero-response cells (hurdle model), or adjustment for diabetes status and glucose. Donor-level trends were weak and non-significant (n=21-24 donors: rho=+0.35 for total exocytosis, p=0.10; rho=+0.27 for the 16.7-to-1 mM static stimulation index, p=0.29), and pseudobulk amplitude gave no consistent signal (rho=-0.12 after covariate adjustment). This analysis is underpowered and is reported as inconclusive; the functional link between islet clock amplitude and secretion is cited from Petrenko et al. (PNAS 2020).

#### 2. UPR/ER-stress amplitude association: cohort-specific, not replicated.

In the discovery atlas a UPR/ER-stress transcriptional program (MANF, DERL3, ISG15, PPIC, SDF2L1; enriched for IRE1alpha/XBP1s chaperones) correlated inversely with donor clock amplitude (rho=-0.61, p=4.7e-6). The association did not replicate in HPAP (n=23 beta donors: rho=+0.21, p=0.31) or Camunas-Soler (n=42: rho=+0.18, p=0.27; T2D subgroup opposite direction), and the cell-level effect size within the discovery atlas was negligible (rho=-0.03). It is therefore reported as a cohort-specific observation, possibly reflecting dissociation/culture stress.

#### 3. beta-alpha coupling erosion: cohort-specific.

Within the 48-donor atlas, beta-alpha amplitude coupling was strong in ND donors (r=0.645, p=0.005) and absent in T2D donors (r=0.044, p=0.87; erosion permutation p=0.031), but this was not replicated in HPAP ND donors (r=+0.06, n=19, p=0.82) or Segerstolpe (n=6/4, opposite direction) (Fig. S9). Cross-cell-type coupling in general was not robustly established after reference calibration: beta-delta correlation was r=0.21 (p=0.16) in Bandesh48 and r=0.43 (p=0.066) in HPAP ND (n=19) - directionally consistent but inconclusive (Fig. 6c); the stronger coupling reported earlier (r=0.48, p=5.6e-4) was an artifact of the mixed-scale calibration (item 7 below).

#### 4. BetaTC6 Bmal1/Clock knockout panel test: underpowered.

In GSE146916 (BetaTC6 beta-cell line; WT, Bmal1-KO and Clock-KO, n=3 each, single time point), the core-12 panel score was lower in Bmal1-KO (Cohen d=-1.51; Mann-Whitney p=0.2) but unchanged in Clock-KO (d=-0.14), and the full-24 score reversed direction (d=+0.69); one KO replicate overlapped WT. With n=3 per group this test is inconclusive and is not used as genetic validation.

#### 5. T1D, aging, spatial transcriptomics.

HPAP T1D beta cells were too sparse for inference (290 cells across 4 T1D donors; all comparisons n.s.; Fig. S4, Table S4); Enge pancreas aging showed no donor-level age association (r=0.21, p=0.61; Table S5); Visium spot-level spatial analyses were negative and exposed INS transcript bleed (not shown). All are reported as inconclusive.

#### 6. Clock gene overlap with the beta-MP5 program.

The beta-MP5 T2D-associated meta-program (50 genes; bioRxiv 2026.11.23.768764) includes one core clock gene, DBP, and is strongly down-regulated in T2D (effect ~-3.3 SD, p=1.05e-5); other beta programs contain BHLHE40 and NR1D1. Program-level abundance is distinct from oscillator strength measured here.

#### 7. Calibration sensitivity: mixed-scale vs reference-calibrated pipeline.

An earlier implementation fitted the template on reference-standardised data but scored cells on whole-population standardisation, so every cell's score inherited the population scale; donor-level technical factors (notably sequencing depth) then acted concordantly across cell types and inflated cross-cell-type coupling. The primary pipeline now (i) standardises every cell with the non-diabetic reference mean and standard deviation and (ii) orthonormalises the template basis (residual template non-orthogonality before orthonormalisation, $a.b/(|a||b|)$

= 0.03), making the per-cell projection approximately rotation-invariant and therefore insensitive to the population phase distribution. The table below lists which numbers changed and which did not. All pipeline-independent validations (Bmal1 knockout, Tempo/scRITMO convergence, the GSE104674 adipose cosinor, the meta-analysis direction) were unchanged, and the HPAP analyses were computed on an independent, frozen pipeline and did not change at all.

##### 8. Phase-distribution equalisation (conservative bound).

Equal-weighting cells across eight phase bins per donor - which reweights cells across depth-correlated phase bins rather than testing invariance - attenuated the reference-calibrated beta-cell difference from -5.1% to -2.7% (Mann-Whitney $p=0.24$). We report this as a conservative lower bound; at donor level the group difference persists after adjusting for the phase-concentration statistic R (ANCOVA beta=-0.136, $p=0.007$), and a coherence-only explanation is bounded at 3.0% under the harmonic model (Supplementary Note 1; Discussion).

##### 9. Subcluster multiple testing and the C4 increase.

The eight-cluster analysis is exploratory. Per-cluster permutation p (BH q): C0 0.073 (0.12), C1 0.075 (0.12), C2 0.033 (0.12), C3 0.176 (0.18), C4 0.026 (0.12), C5 0.073 (0.12), C6 0.142 (0.16), C7 0.138 (0.16); no cluster survives correction for eight tests (minimum BH $q=0.12$; Bonferroni threshold 0.00625). The C4 increase ($d=+0.67$) was not driven by a single gene but by a mixture of template-aligned changes (largest per-gene z-score differences, T2D-ND: PER2 -0.12, DBP -0.08, NPAS2 +0.07, NR1D1 +0.04), interpreted speculatively as retained clock amplitude in the CD63hi/GSIS-enhanced beta-cell state; this is hypothesis-generating only.

##### 10. Sex sensitivity.

In the 48-donor atlas, donor sex was balanced across groups (male 12 ND / 10 T2D; female 5 ND / 7 T2D). Amplitude did not differ by sex (Spearman rho=-0.019, $p=0.92$), and the T2D reduction persisted within sex (male -4.6%, Mann-Whitney $p=0.28$; female -6.1%, $p=0.073$) and after sex adjustment (OLS, T2D $p=0.031$). In the Segerstolpe cohort all six non-diabetic donors were female, so sex adjustment is not meaningful there; this is noted as a cohort property.

##### 11. Random-panel permutation: clock-panel specificity.

The entire reference-calibrated pipeline was repeated on 1,000 random 11-gene panels drawn from a pool of 2,200 genes matched to the core panel for mean expression (0.028-0.239 log units) and detection rate (0.073-0.395). Random panels showed a mean T2D donor-level effect of +4.3% (median +3.9%, s.d. 3.2%; range -5.5% to +21.5%) - the opposite direction to the clock panel - while the core panel’s -5.1% was below 999 of the 1,000 random panels (one-sided permutation $P=0.001$). The T2D amplitude reduction is therefore specific to the clock gene set and cannot be explained as a generic transcriptional, cell-state or sequencing-depth correlate. The positive mean of the random-panel null (+4.3%) is itself informative: non-clock panels track T2D-upregulated state programs, consistent with the state-dominated decomposition of the damping; the opposite sign of the clock panel is therefore the specificity signal.

##### 12. Mouse db/db islet scRNA: no reduction (cross-species exploratory).

GSE200531 (10x; WT and db/db islets, 3 mice per condition pooled; PMID 36339258) was processed with the same reference-calibrated pipeline using the mouse orthologues of the core panel (Arntl, Clock, Per1-3, Cry1-2, Dbp, Nr1d1-2, Tef, Npas2; the human atlas core has eleven of twelve because BMAL1 is stored under the symbol BMAL1), a WT reference template and marker-based beta-cell typing (Ins1/Ins2). Cell-level beta-cell amplitude was not reduced in db/db: 1.059 (n=1,061 WT cells) vs 1.173 (n=227 db/db cells), +10.7% (Mann-Whitney $p=0.41$; bootstrap 95% CI of the difference -6.9% to +31.0%, with cell-resampling within the pooled samples, which does not reflect mouse-level variation). Three caveats apply before this is read as counter-evidence. First, both conditions’ islets were cultured overnight before dissociation in the source study, and culture dampens or desynchronises islet clocks, so this contrast is uninformative for the disease question. Second, db/db mice are hyperphagic with disrupted feeding rhythms, and the islet clock is strongly entrained by feeding time, so an opposite or null direction is mechanistically plausible. Third, the beta-cell filters (>=200 counts, Ins1/Ins2>=5, no other hormone) retained 1,061/6,729 (15.8%) WT but only 227/6,898 (3.3%) db/db cells, so the db/db estimate reflects a deeper, higher-insulin subpopulation and may not represent db/db beta cells as a whole;

after cell-level depth residualisation (pooled ranks) the nominal increase reversed to a small deficit (Mann-Whitney $p=0.003$). This arm is cell-level with cells pooled per condition and no mouse-level replication; it is reported as an exploratory cross-species negative. The transferability claim of the main text refers to the reusability of the framework on any snapshot data, not to cross-species reproducibility of the T2D effect.

#### 13. Gene-count note for the core panel.

The core panel is defined as 12 clock genes (ARNTL, CLOCK, PER1-3, CRY1-2, DBP, NR1D1-2, TEF, NPAS2). In the Bandesh48 atlas ARNTL is stored under the symbol BMAL1 and was not matched by symbol, so all Bandesh48 core-12 analyses use the remaining 11 genes (CLOCK, PER1-3, CRY1-2, DBP, NR1D1-2, TEF, NPAS2); the mouse orthologue analysis used all 12, including Arntl.

#### 14. Amplitude scales in the meta-analysis (Table 2).

Cohort means in Table 2 are on cohort-specific amplitude scales (Segerstolpe beta cells ~0-7; the 48-donor atlas ~1.44; Camunas-Soler ~3.6); $g$ and its CI are scale-free. The Segerstolpe entry is the donor mean of the cell-level depth-residualised amplitude (hence the negative values in Table 2; raw Segerstolpe amplitudes are shown in Fig. 2b).

#### 15. Confounder residualisation details.

Cell-level residualisation on cell-cycle (43-gene score), stress (12-gene score) and depth (linear model) leaves the donor-level T2D-ND difference essentially unchanged: permutation $p=0.026$ (10,000 donor-label permutations; cell-level correlations with amplitude: cell-cycle $r=0.019$, stress $r=0.075$). Depth-only residualisation (rank residual of donor amplitude on donor depth) gives $p=0.013$ (Fig. 3d).

**Pipeline-version comparison (calibration sensitivity). Values are donor-level unless noted.**

| Metric | Legacy (mixed-scale) | Reference-calibrated |
| --- | --- | --- |
| Bandesh48 beta (ND vs T2D) | -5.9% (permutation $p=0.013$) | -5.1% (MW $p=0.042$; permutation $p=0.014$) |
| Bandesh48 alpha | -4.7% (permutation $p=0.065$) | -4.5% (MW $p=0.168$; permutation $p=0.068$) |
| Bandesh48 delta | -4.6% (permutation $p=0.063$) | -3.2% (MW $p=0.091$; permutation $p=0.108$) |
| beta-delta coupling | $r=0.48$, $p=5.6e-4$ | $r=0.21$, $p=0.16$ (depth-residualized 0.19, $p=0.21$) |
| C4 subcluster | $d=+0.08$, $p=0.391$ | $d=+0.67$, $p=0.026$ |
| Meta-analysis (primary) | 6 rows, $g=0.591$ ($p=0.0024$) | 4 independent datasets, $g=0.749$ (0.056-1.442, $p=0.034$, $I^2=55\%$); cluster-robust 6 rows $g=0.530$ (0.057-1.003, $p=0.038$) |
| Bmal1-KO; Tempo/scRITMO; adipose cosinor; meta direction; HPAP | unchanged | unchanged (HPAP pipeline frozen) |

### Supplementary Tables

**Supplementary Table S1 | Donor-level amplitude resource table (177 donor-rows; core-12 panel). Amplitude = donor-mean template score; n cells = beta/alpha/delta cells per donor; Depth = mean UMI counts per cell. ND, non-diabetic; PD, prediabetes; T2D, type 2 diabetes; T1D, type 1 diabetes; Segerstolpe = E-MTAB-5061.**

| Cohort | Donor | Cell type | Disease | Amplitude | n cells | BMI | HbA1c | Depth |
|---|---|---|---|---|---|---|---|---|
| Segerstolpe | H1 | beta | ND | 5.670 | 12 | – | – | 673,027 |
| Segerstolpe | H2 | beta | ND | 5.075 | 48 | – | – | 860,687 |
| Segerstolpe | H3 | beta | ND | 6.551 | 32 | – | – | 330,418 |
| Segerstolpe | H4 | beta | ND | 4.530 | 34 | – | – | 138,750 |
| Segerstolpe | H5 | beta | ND | 5.270 | 10 | – | – | 140,525 |
| Segerstolpe | H6 | beta | ND | 6.569 | 35 | – | – | 369,920 |
| Segerstolpe | T2D1 | beta | T2D | 4.969 | 10 | – | – | 858,114 |
| Segerstolpe | T2D2 | beta | T2D | 4.707 | 14 | – | – | 232,613 |
| Segerstolpe | T2D3 | beta | T2D | 3.692 | 11 | – | – | 152,181 |
| Segerstolpe | T2D4 | beta | T2D | 4.745 | 64 | – | – | 275,849 |
| Bandesh48 | HP-20152-01 | beta | ND | 1.475 | 1893 | 20.2 | 5.2 | 20,619 |
| Bandesh48 | HP17117-01 T2D | beta | T2D | 1.379 | 1180 | 35.6 | 7.1 | 20,259 |
| Bandesh48 | HP1720901T2D | beta | T2D | 1.361 | 2189 | 42.8 | 6.6 | 19,053 |
| Bandesh48 | HP17225-01T2D | beta | T2D | 1.264 | 833 | 27.7 | 6.5 | 23,091 |
| Bandesh48 | HP17300-01T2D | beta | T2D | 1.515 | 584 | 27.7 | 6.3 | 27,821 |
| Bandesh48 | HP18054-01 | beta | ND | 1.445 | 2691 | 25.3 | 5.3 | 14,712 |
| Bandesh48 | HP18304 | beta | ND | 1.396 | 672 | 27.3 | 5.4 | 18,882 |
| Bandesh48 | HP18320-01T2D | beta | T2D | 1.428 | 890 | 27.4 | 7.9 | 17,405 |
| Bandesh48 | HP19044-01T2D | beta | T2D | 1.417 | 1120 | 33.0 | 13.1 | 22,887 |
| Bandesh48 | HP19047-01 | beta | ND | 1.373 | 2865 | 22.7 | 4.8 | 28,672 |
| Bandesh48 | SAMN08768799 | beta | ND | 1.322 | 1069 | 35.6 | 5.1 | 23,794 |
| Bandesh48 | SAMN08769026 | beta | T2D | 1.238 | 581 | 38.1 | 8.2 | 24,638 |
| Bandesh48 | SAMN09370567 | beta | ND | 1.379 | 2117 | 28.5 | 5.2 | 17,919 |
| Bandesh48 | SAMN10372788 | beta | T2D | 1.508 | 1096 | 35.4 | 9.9 | 14,816 |
| Bandesh48 | SAMN10439569 | beta | PD | 1.573 | 1409 | 30.0 | 6.0 | 12,582 |
| Bandesh48 | SAMN10737781 | beta | ND | 1.364 | 1165 | 27.2 | 4.7 | 35,564 |
| Bandesh48 | SAMN10832912 | beta | T2D | 1.234 | 2059 | 33.7 | 8.0 | 27,499 |
| Bandesh48 | SAMN10873960 | beta | ND | 1.433 | 2287 | 24.6 | 5.1 | 20,314 |
| Bandesh48 | SAMN11008921 | beta | PD | 1.449 | 877 | 33.3 | 5.7 | 19,818 |
| Bandesh48 | SAMN11157311 | beta | T2D | 1.397 | 1880 | 31.7 | 7.3 | 12,191 |
| Bandesh48 | SAMN11373103 | beta | PD | 1.361 | 1370 | 32.0 | 5.8 | 15,423 |
| Bandesh48 | SAMN11380903 | beta | ND | 1.430 | 2399 | 24.2 | 5.5 | 12,426 |
| Bandesh48 | SAMN11476721 | beta | PD | 1.544 | 2616 | 32.8 | 6.0 | 24,979 |
| Bandesh48 | SAMN11483342 | beta | PD | 1.506 | 1921 | 39.8 | 6.4 | 16,647 |
| Bandesh48 | SAMN11522709 | beta | PD | 1.423 | 4480 | 26.7 | 5.7 | 16,474 |
| Bandesh48 | SAMN11523048 | beta | ND | 1.545 | 3309 | 33.4 | 5.4 | 19,614 |
| Bandesh48 | SAMN11633049 | beta | ND | 1.615 | 1293 | 38.8 | 5.4 | 30,142 |
| Bandesh48 | SAMN11642375 | beta | T2D | 1.280 | 1336 | 32.5 | 6.7 | 32,911 |
| Bandesh48 | SAMN11864195 | beta | ND | 1.502 | 2431 | 40.0 | 5.5 | 15,862 |
| Bandesh48 | SAMN11867362 | beta | PD | 1.491 | 1825 | 32.6 | 5.8 | 17,434 |
| Bandesh48 | SAMN12022246 | beta | PD | 1.450 | 2568 | 28.4 | 5.9 | 19,777 |
| Bandesh48 | SAMN12500521 | beta | ND | 1.411 | 1659 | 29.0 | 5.1 | 24,125 |

| Cohort | Donor | Cell type | Disease | Amplitude | n cells | BMI | HbA1c | Depth |
|---|---|---|---|---|---|---|---|---|
| Bandesh48 | SAMN12633894 | beta | PD | 1.276 | 1017 | 32.9 | 5.7 | 31,859 |
| Bandesh48 | SAMN12634037 | beta | T2D | 1.342 | 485 | 31.7 | 5.9 | 32,688 |
| Bandesh48 | SAMN12673306 | beta | ND | 1.513 | 405 | 28.4 | 5.6 | 27,173 |
| Bandesh48 | SAMN13108021 | beta | ND | 1.262 | 1157 | 25.0 | 5.5 | 32,285 |
| Bandesh48 | SAMN13319813 | beta | PD | 1.359 | 2935 | 26.6 | 6.1 | 19,706 |
| Bandesh48 | SAMN13320559 | beta | T2D | 1.482 | 947 | 24.7 | 6.1 | 17,864 |
| Bandesh48 | SAMN13866285 | beta | PD | 1.372 | 3369 | 27.1 | 5.8 | 22,791 |
| Bandesh48 | SAMN13901790 | beta | T2D | 1.433 | 1214 | 25.8 | 6.7 | 23,182 |
| Bandesh48 | SAMN14255441 | beta | PD | 1.379 | 1934 | 25.7 | 5.9 | 20,259 |
| Bandesh48 | SAMN15337453 | beta | ND | 1.656 | 1700 | 24.2 | 5.2 | 24,157 |
| Bandesh48 | SAMN16365027 | beta | T2D | 1.343 | 2147 | 28.5 | 7.6 | 28,275 |
| Bandesh48 | SAMN16373925 | beta | PD | 1.548 | 715 | 31.6 | 5.9 | 33,926 |
| Bandesh48 | SAMN16547514 | beta | ND | 1.439 | 2535 | 28.3 | 4.6 | 25,614 |
| Bandesh48 | SAMN17209843 | beta | T2D | 1.322 | 1515 | 43.9 | 7.0 | 25,581 |
| Bandesh48 | SAMN17528599 | beta | PD | 1.375 | 3905 | 29.9 | 5.8 | 20,375 |
| Bandesh48 | SAMN17831932 | beta | T2D | 1.365 | 852 | 41.3 | 7.5 | 24,143 |
| Bandesh48 | HP-20152-01 | alpha | ND | 1.366 | 1140 | 20.2 | 5.2 | 12,323 |
| Bandesh48 | HP17117-01 T2D | alpha | T2D | 1.209 | 1576 | 35.6 | 7.1 | 14,877 |
| Bandesh48 | HP1720901T2D | alpha | T2D | 1.230 | 2323 | 42.8 | 6.6 | 11,977 |
| Bandesh48 | HP17225-01T2D | alpha | T2D | 1.187 | 1142 | 27.7 | 6.5 | 14,333 |
| Bandesh48 | HP17300-01T2D | alpha | T2D | 1.200 | 863 | 27.7 | 6.3 | 16,436 |
| Bandesh48 | HP18054-01 | alpha | ND | 1.326 | 902 | 25.3 | 5.3 | 9,257 |
| Bandesh48 | HP18304 | alpha | ND | 1.257 | 612 | 27.3 | 5.4 | 12,544 |
| Bandesh48 | HP18320-01T2D | alpha | T2D | 1.295 | 1595 | 27.4 | 7.9 | 11,452 |
| Bandesh48 | HP19044-01T2D | alpha | T2D | 1.501 | 2587 | 33.0 | 13.1 | 15,525 |
| Bandesh48 | HP19047-01 | alpha | ND | 1.481 | 1983 | 22.7 | 4.8 | 15,598 |
| Bandesh48 | SAMN08768799 | alpha | ND | 1.272 | 598 | 35.6 | 5.1 | 12,559 |
| Bandesh48 | SAMN08769026 | alpha | T2D | 1.194 | 1584 | 38.1 | 8.2 | 13,667 |
| Bandesh48 | SAMN09370567 | alpha | ND | 1.264 | 2342 | 28.5 | 5.2 | 9,853 |
| Bandesh48 | SAMN10372788 | alpha | T2D | 1.356 | 845 | 35.4 | 9.9 | 10,158 |
| Bandesh48 | SAMN10439569 | alpha | PD | 1.385 | 1190 | 30.0 | 6.0 | 9,226 |
| Bandesh48 | SAMN10737781 | alpha | ND | 1.355 | 1559 | 27.2 | 4.7 | 18,534 |
| Bandesh48 | SAMN10832912 | alpha | T2D | 1.471 | 1648 | 33.7 | 8.0 | 11,443 |
| Bandesh48 | SAMN10873960 | alpha | ND | 1.430 | 2324 | 24.6 | 5.1 | 9,927 |
| Bandesh48 | SAMN11008921 | alpha | PD | 1.352 | 1172 | 33.3 | 5.7 | 10,291 |
| Bandesh48 | SAMN11157311 | alpha | T2D | 1.427 | 1869 | 31.7 | 7.3 | 5,812 |
| Bandesh48 | SAMN11373103 | alpha | PD | 1.454 | 1096 | 32.0 | 5.8 | 8,430 |
| Bandesh48 | SAMN11380903 | alpha | ND | 1.404 | 1910 | 24.2 | 5.5 | 6,991 |
| Bandesh48 | SAMN11476721 | alpha | PD | 1.440 | 1863 | 32.8 | 6.0 | 14,766 |
| Bandesh48 | SAMN11483342 | alpha | PD | 1.469 | 3661 | 39.8 | 6.4 | 7,537 |
| Bandesh48 | SAMN11522709 | alpha | PD | 1.415 | 2347 | 26.7 | 5.7 | 8,929 |
| Bandesh48 | SAMN11523048 | alpha | ND | 1.430 | 3015 | 33.4 | 5.4 | 12,953 |
| Bandesh48 | SAMN11633049 | alpha | ND | 1.511 | 1029 | 38.8 | 5.4 | 18,907 |
| Bandesh48 | SAMN11642375 | alpha | T2D | 1.411 | 2490 | 32.5 | 6.7 | 17,525 |
| Bandesh48 | SAMN11864195 | alpha | ND | 1.563 | 1233 | 40.0 | 5.5 | 8,103 |
| Bandesh48 | SAMN11867362 | alpha | PD | 1.600 | 2596 | 32.6 | 5.8 | 8,239 |

| Cohort | Donor | Cell type | Disease | Amplitude | n cells | BMI | HbA1c | Depth |
| --- | --- | --- | --- | --- | --- | --- | --- | --- |
| Bandesh48 | SAMN12022246 | alpha | PD | 1.557 | 418 | 28.4 | 5.9 | 10,458 |
| Bandesh48 | SAMN12500521 | alpha | ND | 1.440 | 2097 | 29.0 | 5.1 | 11,231 |
| Bandesh48 | SAMN12633894 | alpha | PD | 1.330 | 906 | 32.9 | 5.7 | 17,531 |
| Bandesh48 | SAMN12634037 | alpha | T2D | 1.552 | 786 | 31.7 | 5.9 | 18,072 |
| Bandesh48 | SAMN12673306 | alpha | ND | 1.515 | 810 | 28.4 | 5.6 | 13,849 |
| Bandesh48 | SAMN13108021 | alpha | ND | 1.291 | 871 | 25.0 | 5.5 | 18,618 |
| Bandesh48 | SAMN13319813 | alpha | PD | 1.342 | 1765 | 26.6 | 6.1 | 10,708 |
| Bandesh48 | SAMN13320559 | alpha | T2D | 1.574 | 808 | 24.7 | 6.1 | 10,413 |
| Bandesh48 | SAMN13866285 | alpha | PD | 1.383 | 872 | 27.1 | 5.8 | 12,617 |
| Bandesh48 | SAMN13901790 | alpha | T2D | 1.270 | 985 | 25.8 | 6.7 | 12,980 |
| Bandesh48 | SAMN14255441 | alpha | PD | 1.513 | 1296 | 25.7 | 5.9 | 11,214 |
| Bandesh48 | SAMN15337453 | alpha | ND | 1.537 | 449 | 24.2 | 5.2 | 13,072 |
| Bandesh48 | SAMN16365027 | alpha | T2D | 1.447 | 1134 | 28.5 | 7.6 | 13,782 |
| Bandesh48 | SAMN16373925 | alpha | PD | 1.475 | 496 | 31.6 | 5.9 | 16,609 |
| Bandesh48 | SAMN16547514 | alpha | ND | 1.641 | 572 | 28.3 | 4.6 | 16,574 |
| Bandesh48 | SAMN17209843 | alpha | T2D | 1.379 | 3023 | 43.9 | 7.0 | 12,552 |
| Bandesh48 | SAMN17528599 | alpha | PD | 1.315 | 1004 | 29.9 | 5.8 | 14,621 |
| Bandesh48 | SAMN17831932 | alpha | T2D | 1.293 | 801 | 41.3 | 7.5 | 17,858 |
| HPAP | HPAP019 | beta | ND | 2.738 | 3183 | – | – | 23,277 |
| HPAP | HPAP020 | beta | T1D | 2.759 | 198 | – | – | 16,522 |
| HPAP | HPAP021 | beta | T1D | 3.120 | 80 | – | – | 12,148 |
| HPAP | HPAP022 | beta | ND | 3.054 | 1118 | – | – | 17,305 |
| HPAP | HPAP023 | beta | T1D | 3.320 | 2 | – | – | 10,906 |
| HPAP | HPAP024 | beta | ND | 2.227 | 88 | – | – | 45,078 |
| HPAP | HPAP026 | beta | ND | 3.473 | 72 | – | – | 28,919 |
| HPAP | HPAP028 | beta | T1D | 4.507 | 10 | – | – | 5,867 |
| HPAP | HPAP029 | beta | ND | 3.920 | 30 | – | – | 7,112 |
| HPAP | HPAP034 | beta | ND | 3.958 | 12 | – | – | 34,996 |
| HPAP | HPAP035 | beta | ND | 3.410 | 407 | – | – | 21,795 |
| HPAP | HPAP036 | beta | ND | 4.242 | 274 | – | – | 20,116 |
| HPAP | HPAP037 | beta | ND | 2.404 | 438 | – | – | 26,035 |
| HPAP | HPAP038 | beta | ND | 2.889 | 1044 | – | – | 36,588 |
| HPAP | HPAP039 | beta | ND | 2.791 | 103 | – | – | 9,066 |
| HPAP | HPAP040 | beta | ND | 3.238 | 303 | – | – | 34,880 |
| HPAP | HPAP042 | beta | ND | 2.778 | 100 | – | – | 14,699 |
| HPAP | HPAP043 | beta | ND | 2.853 | 274 | – | – | 42,765 |
| HPAP | HPAP044 | beta | ND | 3.121 | 129 | – | – | 18,963 |
| HPAP | HPAP045 | beta | ND | 3.470 | 1058 | – | – | 13,934 |
| HPAP | HPAP047 | beta | ND | 2.810 | 129 | – | – | 5,827 |
| HPAP | HPAP049 | beta | ND | 2.212 | 948 | – | – | 28,807 |
| HPAP | HPAP050 | beta | ND | 2.402 | 366 | – | – | 31,565 |
| HPAP | HPAP019 | alpha | ND | 3.368 | 201 | – | – | 10,916 |
| HPAP | HPAP020 | alpha | T1D | 3.087 | 629 | – | – | 13,639 |
| HPAP | HPAP021 | alpha | T1D | 3.273 | 330 | – | – | 15,537 |
| HPAP | HPAP022 | alpha | ND | 3.078 | 1717 | – | – | 17,269 |
| HPAP | HPAP023 | alpha | T1D | 3.235 | 17 | – | – | 14,067 |

| Cohort | Donor | Cell type | Disease | Amplitude | n cells | BMI | HbA1c | Depth |
|---|---|---|---|---|---|---|---|---|
| HPAP | HPAP024 | alpha | ND | 2.252 | 53 | – | – | 13,453 |
| HPAP | HPAP026 | alpha | ND | 3.233 | 96 | – | – | 9,307 |
| HPAP | HPAP028 | alpha | T1D | 2.790 | 173 | – | – | 5,347 |
| HPAP | HPAP029 | alpha | ND | 2.919 | 89 | – | – | 6,766 |
| HPAP | HPAP032 | alpha | T1D | 3.078 | 28 | – | – | 6,511 |
| HPAP | HPAP034 | alpha | ND | 2.763 | 56 | – | – | 16,636 |
| HPAP | HPAP035 | alpha | ND | 2.707 | 653 | – | – | 7,747 |
| HPAP | HPAP036 | alpha | ND | 3.080 | 621 | – | – | 9,682 |
| HPAP | HPAP037 | alpha | ND | 2.791 | 412 | – | – | 8,931 |
| HPAP | HPAP038 | alpha | ND | 3.632 | 758 | – | – | 10,691 |
| HPAP | HPAP039 | alpha | ND | 2.816 | 52 | – | – | 5,537 |
| HPAP | HPAP040 | alpha | ND | 2.992 | 1016 | – | – | 12,591 |
| HPAP | HPAP042 | alpha | ND | 3.032 | 48 | – | – | 5,988 |
| HPAP | HPAP043 | alpha | ND | 2.846 | 89 | – | – | 14,780 |
| HPAP | HPAP044 | alpha | ND | 2.796 | 58 | – | – | 5,994 |
| HPAP | HPAP045 | alpha | ND | 3.558 | 1436 | – | – | 10,091 |
| HPAP | HPAP047 | alpha | ND | 3.394 | 56 | – | – | 2,264 |
| HPAP | HPAP049 | alpha | ND | 3.325 | 1400 | – | – | 11,766 |
| HPAP | HPAP050 | alpha | ND | 2.902 | 981 | – | – | 7,508 |
| HPAP | HPAP019 | delta | ND | 2.830 | 193 | – | – | 15,696 |
| HPAP | HPAP020 | delta | T1D | 3.404 | 36 | – | – | 11,184 |
| HPAP | HPAP021 | delta | T1D | 2.910 | 37 | – | – | 23,801 |
| HPAP | HPAP022 | delta | ND | 2.738 | 203 | – | – | 18,574 |
| HPAP | HPAP023 | delta | T1D | 3.519 | 7 | – | – | 4,925 |
| HPAP | HPAP024 | delta | ND | 2.448 | 11 | – | – | 25,951 |
| HPAP | HPAP026 | delta | ND | 3.959 | 23 | – | – | 10,530 |
| HPAP | HPAP028 | delta | T1D | 2.634 | 26 | – | – | 2,137 |
| HPAP | HPAP029 | delta | ND | 2.967 | 55 | – | – | 9,029 |
| HPAP | HPAP032 | delta | T1D | 3.058 | 6 | – | – | 10,988 |
| HPAP | HPAP034 | delta | ND | 2.313 | 11 | – | – | 4,873 |
| HPAP | HPAP035 | delta | ND | 3.123 | 66 | – | – | 9,285 |
| HPAP | HPAP036 | delta | ND | 3.025 | 81 | – | – | 9,030 |
| HPAP | HPAP037 | delta | ND | 2.218 | 29 | – | – | 12,822 |
| HPAP | HPAP038 | delta | ND | 4.155 | 154 | – | – | 18,714 |
| HPAP | HPAP039 | delta | ND | 3.186 | 2 | – | – | 6,134 |
| HPAP | HPAP040 | delta | ND | 3.818 | 41 | – | – | 19,401 |
| HPAP | HPAP042 | delta | ND | 2.789 | 25 | – | – | 8,327 |
| HPAP | HPAP043 | delta | ND | 3.076 | 28 | – | – | 20,503 |
| HPAP | HPAP044 | delta | ND | 3.512 | 25 | – | – | 13,073 |
| HPAP | HPAP045 | delta | ND | 4.411 | 71 | – | – | 22,154 |
| HPAP | HPAP047 | delta | ND | 3.284 | 12 | – | – | 4,754 |
| HPAP | HPAP049 | delta | ND | 2.914 | 79 | – | – | 18,725 |
| HPAP | HPAP050 | delta | ND | 2.212 | 38 | – | – | 24,405 |

**Supplementary Table S2 | GSE104674 adipose tissue: per-gene cosinor amplitude (T2D vs healthy). Group-level rhythmic transcripts at FDR<0.1: 636 (healthy) vs 249 (T2D).**

| Gene | amp T2D | amp Healthy | Ratio | p |
|---|---|---|---|---|
| NR1D1 | 1.732 | 2.323 | 0.75 | 0.00866 |
| PER1 | 0.760 | 1.225 | 0.62 | 0.0152 |
| PER3 | 0.845 | 1.268 | 0.67 | 0.0152 |
| NR1D2 | 0.837 | 1.138 | 0.74 | 0.0411 |
| HLF | 0.664 | 1.115 | 0.60 | 0.0649 |
| TEF | 0.922 | 1.129 | 0.82 | 0.0649 |
| CRY2 | 0.371 | 0.487 | 0.76 | 0.132 |
| TIMELESS | 0.268 | 0.424 | 0.63 | 0.132 |
| KLF10 | 0.347 | 0.242 | 1.43 | 0.18 |
| NPAS2 | 0.987 | 1.154 | 0.86 | 0.18 |
| PER2 | 0.668 | 0.867 | 0.77 | 0.24 |
| BHLHE40 | 0.438 | 0.654 | 0.67 | 0.24 |
| CLOCK | 0.145 | 0.248 | 0.58 | 0.394 |
| FBXL3 | 0.121 | 0.186 | 0.65 | 0.394 |
| ARNTL | 0.822 | 1.090 | 0.75 | 0.394 |
| RORA | 0.286 | 0.440 | 0.65 | 0.485 |
| BHLHE41 | 0.400 | 0.632 | 0.63 | 0.485 |
| USP2 | 0.627 | 0.656 | 0.95 | 0.589 |
| NFIL3 | 0.848 | 0.915 | 0.93 | 0.589 |
| SIK1 | 0.713 | 0.807 | 0.88 | 0.699 |
| CRY1 | 0.431 | 0.422 | 1.02 | 0.937 |
| DBP | 0.908 | 0.842 | 1.08 | 1 |

**Supplementary Table S3 | Camunas-Soler patch-seq beta cells: donor-level amplitude (n=38 donors: 23 ND, 15 T2D; donor-level difference null, Hedges' g=0.00).**

| Donor | Disease | Amplitude | n cells | Depth |
|---|---|---|---|---|
| 1001200501 | ND | 2.823 | 82 | 794,135 |
| 1001200502 | T2D | 3.415 | 59 | 825,595 |
| 1001200503 | ND | 4.406 | 27 | 528,999 |
| 1001200504 | ND | 3.713 | 30 | 279,984 |
| 1001200505 | T2D | 2.818 | 25 | 313,449 |
| 1001200506 | T2D | 3.445 | 22 | 478,226 |
| 1001200507 | ND | 2.959 | 5 | 547,511 |
| 1001200508 | T2D | 2.425 | 54 | 732,647 |
| 1001200509 | ND | 3.500 | 104 | 935,010 |
| 1001200510 | T2D | 2.727 | 64 | 158,464 |
| 1001200511 | T2D | 3.453 | 52 | 105,687 |
| 1001200514 | ND | 3.611 | 11 | 271,017 |
| 1001200515 | ND | 4.094 | 1 | 6,143 |
| 1001200516 | ND | 4.434 | 35 | 534,342 |

| Donor | Disease | Amplitude | n cells | Depth |
| --- | --- | --- | --- | --- |
| 1001200517 | ND | 3.645 | 80 | 661,003 |
| 1001200518 | T2D | 3.342 | 156 | 547,840 |
| 1001200519 | T2D | 3.307 | 17 | 594,769 |
| 1001200520 | ND | 3.597 | 15 | 213,811 |
| 1001200521 | ND | 3.374 | 128 | 602,537 |
| 1001200522 | T2D | 3.496 | 73 | 315,583 |
| 1001200601 | ND | 4.486 | 15 | 862,774 |
| 1001200602 | T2D | 4.741 | 17 | 1,246,864 |
| 1001200603 | T2D | 5.340 | 11 | 1,330,956 |
| 1001200604 | ND | 2.626 | 14 | 552,023 |
| 1001200605 | ND | 3.960 | 17 | 624,960 |
| 1001200606 | ND | 3.120 | 25 | 369,088 |
| 1001200607 | ND | 4.348 | 18 | 667,408 |
| 1001200608 | ND | 3.693 | 26 | 601,291 |
| 1001200609 | T2D | 4.525 | 30 | 1,091,324 |
| 1001200610 | ND | 3.144 | 17 | 988,470 |
| 1001200611 | T2D | 3.513 | 3 | 1,529,261 |
| 1001200612 | ND | 3.989 | 5 | 916,236 |
| 1001200614 | ND | 5.865 | 25 | 636,846 |
| 1001200615 | ND | 2.408 | 4 | 455,686 |
| 1001200617 | ND | 3.025 | 6 | 587,008 |
| 1001200618 | T2D | 3.991 | 11 | 1,168,849 |
| 1001200619 | ND | 3.068 | 18 | 389,912 |
| 1001200621 | T2D | 4.119 | 9 | 656,466 |

**Supplementary Table S4 | HPAP donor-level amplitude by cell type (beta/alpha/delta; 23 beta donors: 19 ND, 4 T1D).**

| Donor | Group | amp beta | amp alpha | amp delta | n cells (beta) | nCount (beta) |
| --- | --- | --- | --- | --- | --- | --- |
| HPAP019 | ND | 2.738 | 3.368 | 2.830 | 3183 | 23,277 |
| HPAP020 | T1D | 2.759 | 3.087 | 3.404 | 198 | 16,522 |
| HPAP021 | T1D | 3.120 | 3.273 | 2.910 | 80 | 12,148 |
| HPAP022 | ND | 3.054 | 3.078 | 2.738 | 1118 | 17,305 |
| HPAP023 | T1D | 3.320 | 3.235 | 3.519 | 2 | 10,906 |
| HPAP024 | ND | 2.227 | 2.252 | 2.448 | 88 | 45,078 |
| HPAP026 | ND | 3.473 | 3.233 | 3.959 | 72 | 28,919 |
| HPAP028 | T1D | 4.507 | 2.790 | 2.634 | 10 | 5,867 |
| HPAP029 | ND | 3.920 | 2.919 | 2.967 | 30 | 7,112 |
| HPAP034 | ND | 3.958 | 2.763 | 2.313 | 12 | 34,996 |
| HPAP035 | ND | 3.410 | 2.707 | 3.123 | 407 | 21,795 |
| HPAP036 | ND | 4.242 | 3.080 | 3.025 | 274 | 20,116 |
| HPAP037 | ND | 2.404 | 2.791 | 2.218 | 438 | 26,035 |

| Donor | Group | amp beta | amp alpha | amp delta | n cells (beta) | nCount (beta) |
|---|---|---|---|---|---|---|
| HPAP038 | ND | 2.889 | 3.632 | 4.155 | 1044 | 36,588 |
| HPAP039 | ND | 2.791 | 2.816 | 3.186 | 103 | 9,066 |
| HPAP040 | ND | 3.238 | 2.992 | 3.818 | 303 | 34,880 |
| HPAP042 | ND | 2.778 | 3.032 | 2.789 | 100 | 14,699 |
| HPAP043 | ND | 2.853 | 2.846 | 3.076 | 274 | 42,765 |
| HPAP044 | ND | 3.121 | 2.796 | 3.512 | 129 | 18,963 |
| HPAP045 | ND | 3.470 | 3.558 | 4.411 | 1058 | 13,934 |
| HPAP047 | ND | 2.810 | 3.394 | 3.284 | 129 | 5,827 |
| HPAP049 | ND | 2.212 | 3.325 | 2.914 | 948 | 28,807 |
| HPAP050 | ND | 2.402 | 2.902 | 2.212 | 366 | 31,565 |

**Supplementary Table S5 | Enge pancreas cohort (GSE81547): donor-level beta-cell amplitude vs age (no association, $r=0.21$, $p=0.61$).**

| Donor | Age (y) | n cells | amp mean | amp_res mean |
|---|---|---|---|---|
| 1yr_male | 1 | 48 | 3.759 | -0.109 |
| 21yr_male | 21 | 4 | 2.810 | -1.173 |
| 22yr_male | 22 | 89 | 3.158 | -0.464 |
| 38yr_female | 38 | 69 | 5.590 | 1.653 |
| 44yr_female | 44 | 24 | 4.403 | 0.466 |
| 54yr_male | 54 | 36 | 3.610 | -0.332 |
| 5yr_male | 5 | 35 | 3.840 | -0.183 |
| 6yr_male | 6 | 43 | 2.621 | -1.294 |

**Supplementary Table S6 | GSE100660 human islet grafts: clock-gene response to exendin-4 (Ex4) and Ex4+forskolin (Ex4+FK) vs PBS (n=3 each).**

| Gene | log2FC Ex4 | p Ex4 | log2FC Ex4+FK | p Ex4+FK |
|---|---|---|---|---|
| ARNTL | -0.01 | 0.936 | -0.04 | 0.532 |
| CLOCK | 0.01 | 0.916 | -0.17 | 0.0466 |
| PER1 | 0.36 | 0.0827 | -0.17 | 0.358 |
| PER2 | -0.02 | 0.924 | -0.06 | 0.753 |
| PER3 | 0.20 | 0.0722 | 0.31 | 0.103 |
| CRY1 | -0.48 | 0.0364 | -0.57 | 0.0151 |
| CRY2 | -0.19 | 0.255 | -0.07 | 0.115 |
| DBP | 0.31 | 0.155 | 0.79 | 0.0256 |
| NR1D1 | 0.81 | 0.155 | 1.09 | 0.0223 |
| NR1D2 | 0.50 | 0.0937 | 0.83 | 0.0291 |
| TEF | -0.02 | 0.931 | 0.24 | 0.208 |
| HLF | 0.25 | 0.214 | 0.48 | 0.0295 |
| NPAS2 | -0.05 | 0.544 | -0.44 | 0.00369 |
| RORA | 0.04 | 0.68 | -0.21 | 0.13 |
| NFIL3 | -0.31 | 0.0439 | -0.34 | 0.00764 |

| Gene | log2FC Ex4 | p Ex4 | log2FC Ex4+FK | p Ex4+FK |
| --- | --- | --- | --- | --- |
| BHLHE40 | 0.45 | 0.385 | 0.31 | 0.0964 |
| BHLHE41 | -0.35 | 0.022 | 0.07 | 0.424 |
| SIK1 | 1.00 | 0.0207 | 0.14 | 0.405 |
| USP2 | -0.22 | 0.308 | 0.30 | 0.0308 |
| FBXL3 | 0.05 | 0.612 | 0.21 | 0.0988 |
| KLF10 | -0.01 | 0.957 | 0.24 | 0.102 |
| TIMELESS | 0.05 | 0.313 | 0.02 | 0.649 |

**Supplementary Table S7 | Bmal1-knockout mouse liver and skeletal muscle: per-gene clock rhythm amplitude (WT vs KO; NF4/NF16).**

| Gene | A WT liver | A KO liver | FC liver | A WT muscle | A KO muscle | FC muscle |
| --- | --- | --- | --- | --- | --- | --- |
| Nr1d1 | 0.8125 | 0.0070 | -6.6640 | 0.9734 | 0.0661 | -3.8591 |
| Rorc | 0.7388 | 0.1259 | -2.5434 | 0.0308 | 0.0916 | 1.5402 |
| Per2 | 0.5561 | 0.3848 | -0.5300 | 0.2183 | 0.0316 | -2.7495 |
| Bhlhe40 | 0.4407 | 0.1323 | -1.7287 | 0.3182 | 0.0598 | -2.3911 |
| Usp2 | 0.4082 | 0.1771 | -1.2000 | 0.2115 | 0.1640 | -0.3655 |
| Nampt | 0.3998 | 0.0879 | -2.1729 | 0.0155 | 0.0483 | 1.5779 |
| Hlf | 0.3064 | 0.0811 | -1.9049 | 0.0587 | 0.0045 | -3.4295 |
| Cry1 | 0.2614 | 0.1011 | -1.3613 | 0.0536 | 0.0290 | -0.8620 |
| Nr1d2 | 0.1999 | 0.0461 | -2.0919 | 0.0003 | 0.0613 | 5.5501 |
| Per3 | 0.1770 | 0.0022 | -5.7780 | 0.0508 | 0.0030 | -3.6770 |
| Per1 | 0.1466 | 0.1976 | 0.4288 | 0.0078 | 0.1449 | 4.0451 |
| Sik1 | 0.1058 | 0.3222 | 1.5982 | 0.0350 | 0.0294 | -0.2433 |
| Dbp | 0.0915 | 0.0239 | -1.8929 | 0.2483 | 0.0002 | -7.7202 |
| Rora | 0.0870 | 0.1377 | 0.6560 | 0.0465 | 0.0371 | -0.3194 |
| Npas2 | 0.0710 | 0.0497 | -0.5071 | 0.0218 | 0.0145 | -0.5505 |
| Ciart | 0.0523 | 0.0061 | -2.9066 | 0.0342 | 0.0012 | -4.0047 |
| Csnk1a1 | 0.0490 | 0.0114 | -2.0147 | 0.0571 | 0.0077 | -2.7456 |
| Arntl | 0.0463 | 0.0071 | -2.5477 | 0.0863 | 0.0088 | -3.1581 |
| Nfil3 | 0.0238 | 0.0327 | 0.4460 | 0.1396 | 0.1491 | 0.0939 |
| Csnk1d | 0.0177 | 0.0804 | 2.1244 | 0.0088 | 0.0026 | -1.4571 |
| Clock | 0.0144 | 0.0861 | 2.5033 | 0.1398 | 0.0046 | -4.6588 |
| Klf10 | 0.0100 | 0.0203 | 0.9549 | 0.0816 | 0.0939 | 0.1999 |
| Csnk1e | 0.0071 | 0.0108 | 0.5503 | 0.0265 | 0.0130 | -0.9748 |
| Bhlhe41 | 0.0071 | 0.0034 | -0.8686 | 0.2046 | 0.0710 | -1.5144 |
| Tef | 0.0058 | 0.0055 | -0.0703 | 0.0473 | 0.0234 | -0.9861 |
| Timeless | 0.0035 | 0.0041 | 0.1728 | 0.0026 | 0.0052 | 0.7771 |
| Fbxl3 | 0.0003 | 0.0012 | 0.7153 | 0.0000 | 0.0000 | 0.0000 |

**Supplementary Table S8 | Phase-recovery benchmarking context. Values for this study are from the GSE95156 (Fig. 1e) and GSE69889 (Fig. 1c-d) validations; comparator values are as reported by the original methods and by an independent 2026 benchmark (18). Datasets, metrics (median absolute error vs mean absolute error) and protocols differ, so this is context rather than a head-to-head benchmark.**

| Method / source | Data / design | Reported phase error | Note |
| --- | --- | --- | --- |
| This study (template projection) | mouse islet time series, GSE95156 (n=23 samples) | median $\lvert\text{error}\rvert$ 0.60 h; RMSE 0.89 h | sample-level; Fig. 1e |
| This study (template projection) | human synchronized islets, GSE69889 (best donor) | 1.04 h | donor-level recovery; Fig. 1c-d |
| CHIRAL (17) | bulk transcriptomes, 25 datasets (2026 benchmark) | mean MAE 1.80 h (95% CI 1.21-2.97) | lowest of 10 methods + 2 baselines |
| TEMPO (9) | bulk transcriptomes (2026 benchmark) | mean MAE 2.49-2.80 h | original report 1.9-3.8 h |
| Clock-gene baselines (18) | bulk transcriptomes (2026 benchmark) | mean MAE 2.15-2.20 h | two baseline methods |

### Supplementary Figures

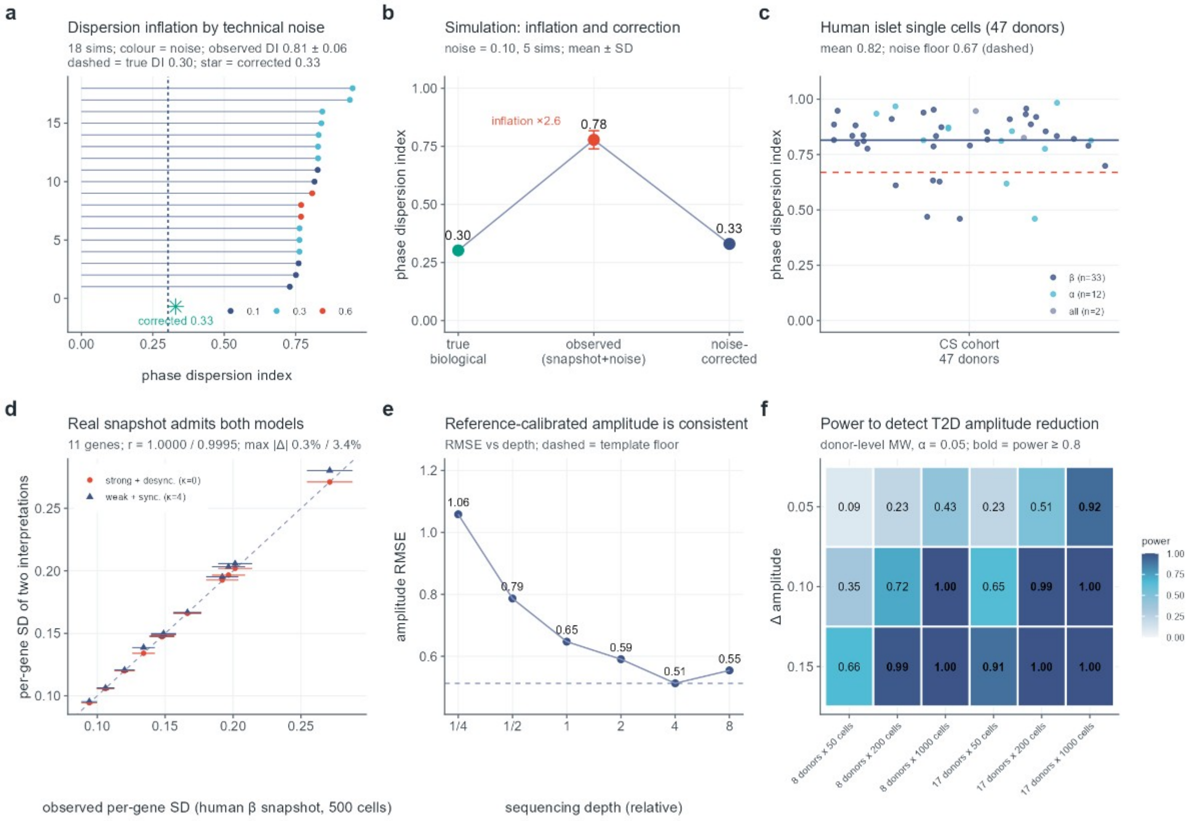



**Supplementary Figure S1 | Identifiability of snapshot oscillator amplitude.**

Six-panel simulation and real-data demonstration: inflation of dispersion estimates under amplitude heterogeneity; reference-calibrated amplitude separates the degenerate populations; noise-floor behaviour in Camunas-Soler islet cells; real-data degeneracy family (500 beta cells); reference-calibrated consistency (RMSE vs depth); power nomogram for donor-level detection.

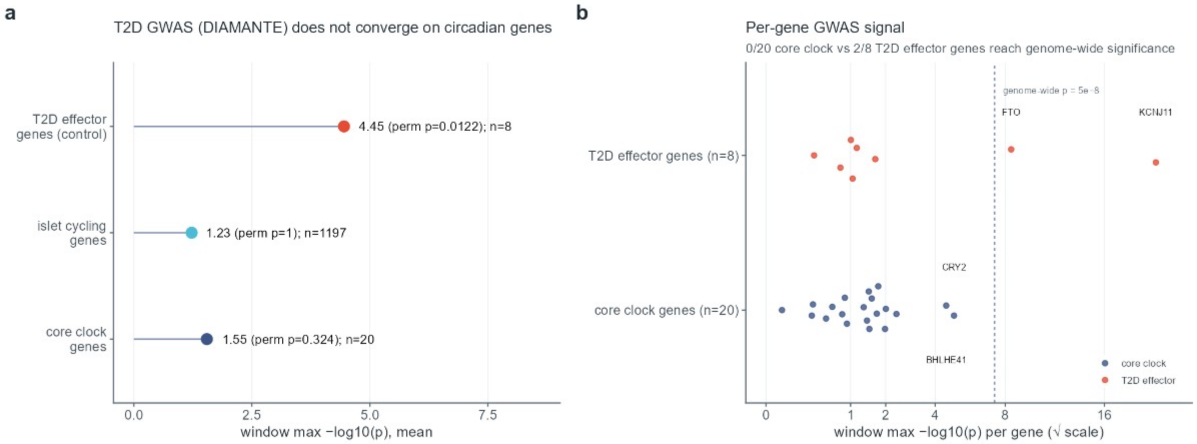


**Supplementary Figure S2 | T2D GWAS signal does not map onto clock genes.**

Window-based enrichment of T2D GWAS signals: core clock genes $p=0.32$; human islet cycling genes $p=1.0$; known T2D effector genes $p=0.012$ (positive control). Per-gene beeswarm shown in panel b.

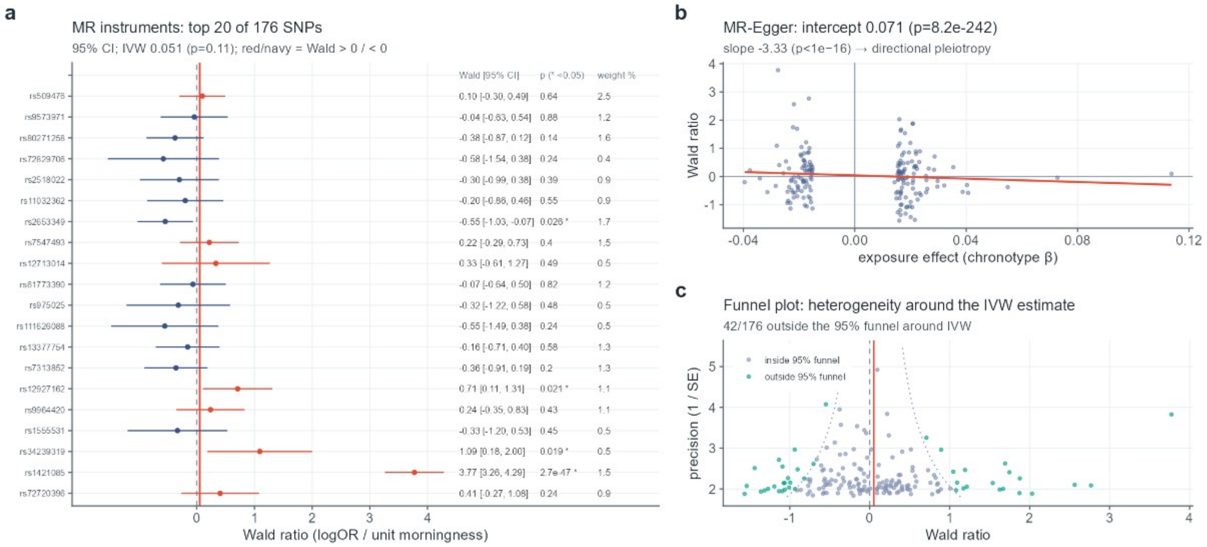



**Supplementary Figure S3 | Mendelian randomization of chronotype on T2D is dominated by directional pleiotropy.**
a, Top-20 Wald ratio forest plot (IVW 0.051, $p=0.11$; $I^2=75\%$). b, Egger scatter (intercept 0.071, $p=8e-242$; slope -3.33). c, Funnel plot.

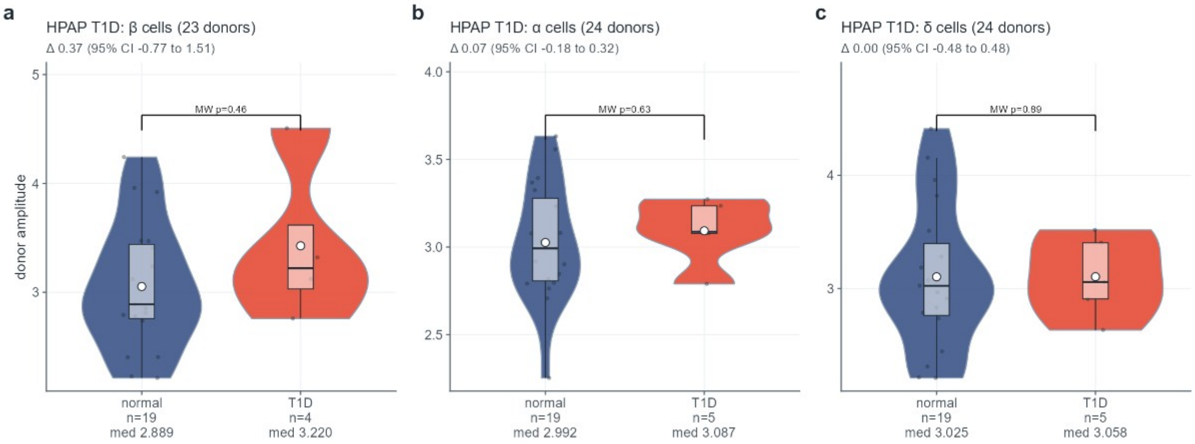



**Supplementary Figure S4 | HPAP T1D beta, alpha and delta cell amplitude.**

Donor-level amplitudes (beeswarm points = donors; diamond = mean; lines = 95% CI of mean; brackets = Mann-Whitney p). The T1D arm is underpowered (290 beta cells across 4 T1D donors) and reported as inconclusive. Note: HPAP24 (the 24-donor T1D-vs-normal cohort) amplitudes were computed with the frozen HPAP pipeline and are on a different scale from the Bandesh48 atlas (values ~3.1 vs ~1.44); all comparisons are within-cohort.

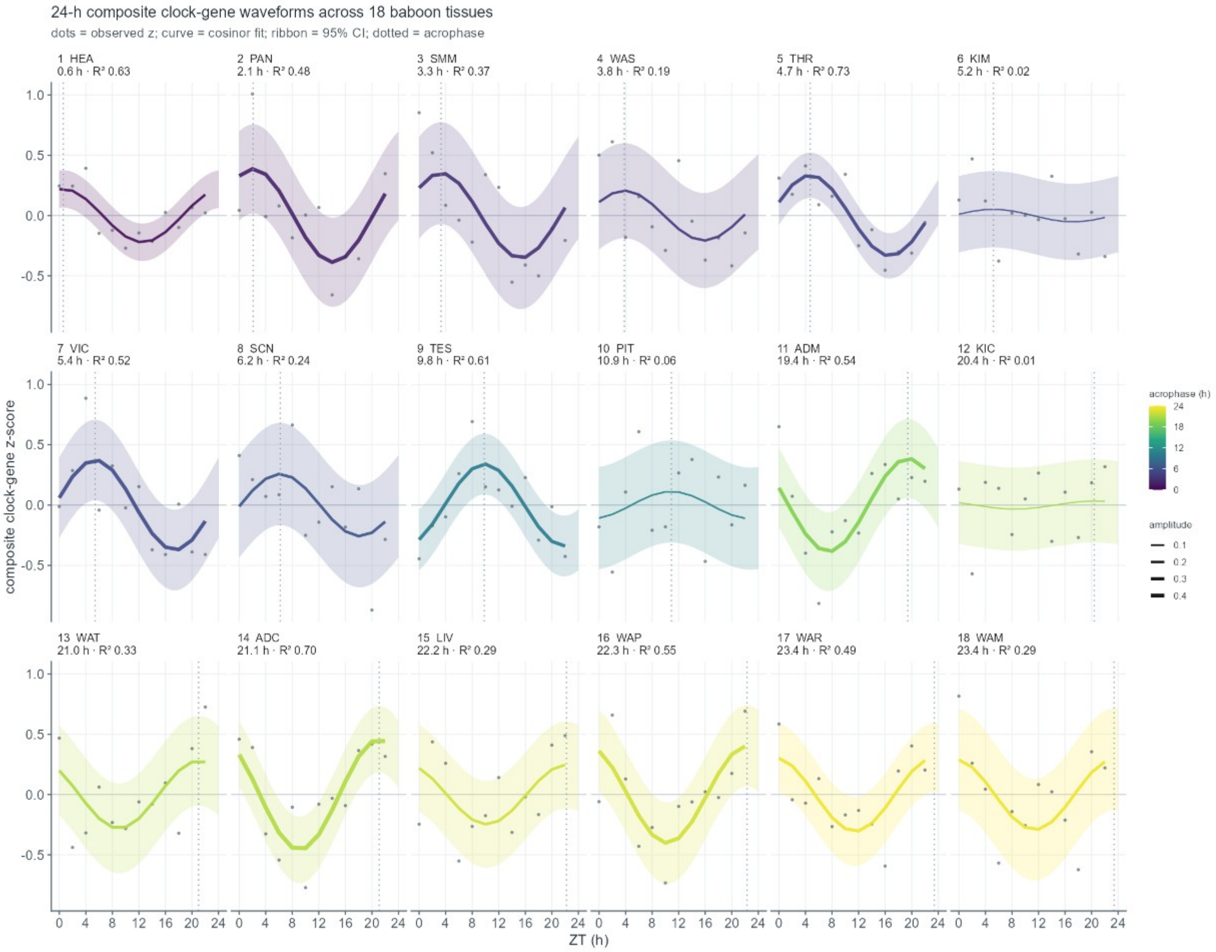


**Supplementary Figure S5 | Composite 24-h clock-gene waveforms across 18 baboon tissues.**

Small-multiple cosinor fits of mean clock-gene z-score across 12 ZT timepoints (observed points, fitted curve, 95% CI ribbon, acrophase dotted line); ordered by acrophase.

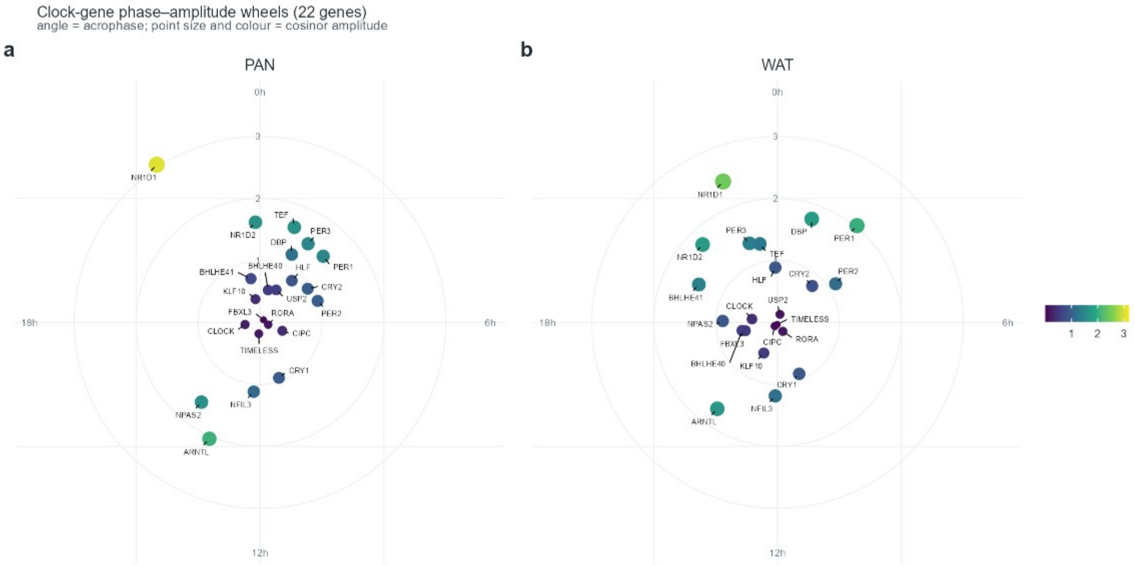


**Supplementary Figure S6 | Per-gene phase-amplitude wheels in pancreas and white adipose tissue.**

Angle = acrophase; radius/size/colour = cosinor amplitude for the 22 clock genes in pancreas (a) and white adipose tissue (b).

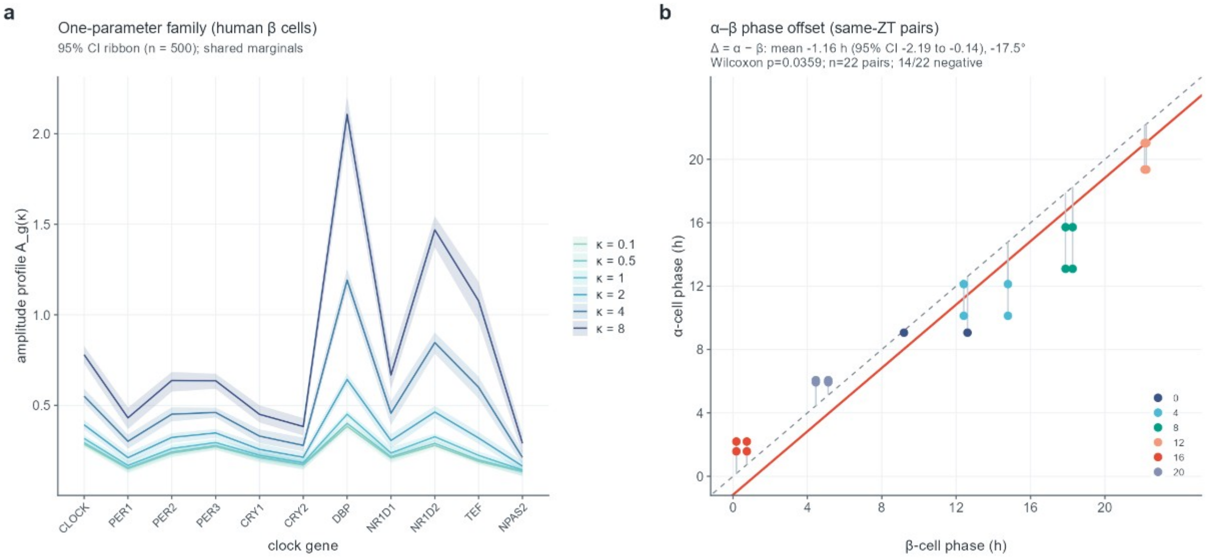



**Supplementary Figure S7 | One-parameter ($A_g$, kappa) solution family and alpha-beta phase offset.**

a, One-parameter family of amplitude-coherence solutions reproducing the observed marginal standard deviations (95% bootstrap ribbon, $n=500$ human beta cells; Fig. 1a). b, Alpha-beta same-ZT paired phase offset (22 pairs; mean difference -1.16 h, 95% CI -2.19 to -0.14; Wilcoxon $p=0.0359$).

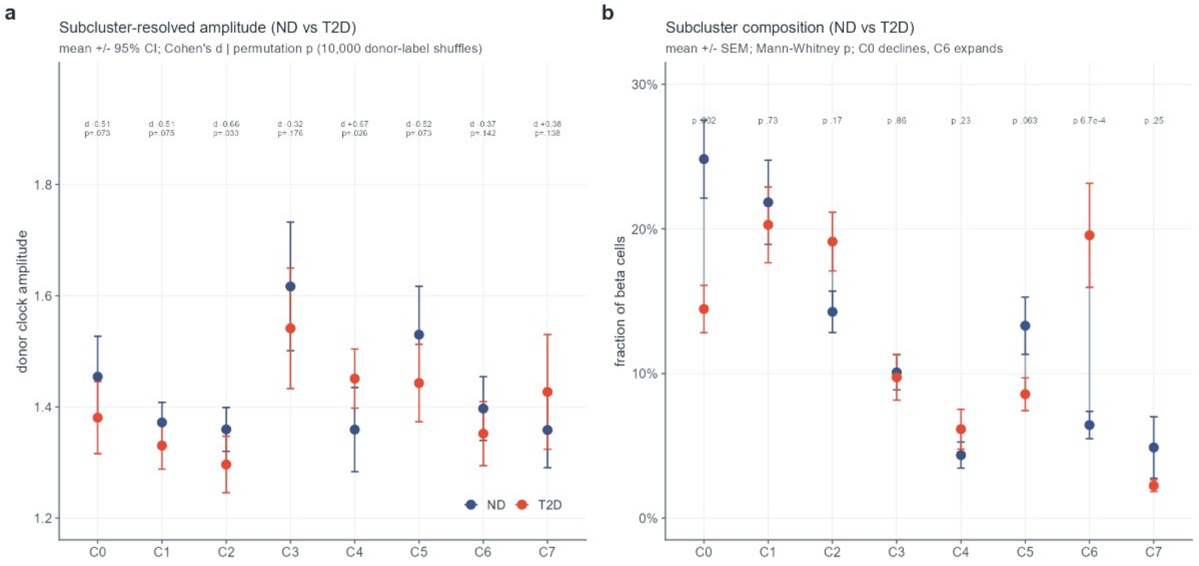



**Supplementary Figure S8 | Subcluster-resolved amplitude and composition (C0-C7, ND vs T2D).**

a, Donor-level clock amplitude by beta-cell subcluster (C0-C7; ND navy, T2D red; mean +/- 95% CI; Cohen's d and permutation p, 10,000 donor-label shuffles, above each cluster). C0 secretory; C5 ER stress; C6 senescence; C4 CD63hi/GSIS-enhanced. Damping spans most clusters (C2 $d=-0.66$ $p=0.033$; C0 $d=-0.51$ $p=0.073$; C1 $d=-0.51$ $p=0.075$; C5 $d=-0.52$ $p=0.073$; C6 $d=-0.37$ $p=0.142$; C3 $d=-0.32$ $p=0.176$), while C4 is higher in T2D ($d=+0.67$, $p=0.026$) and C7 shows a nominal increase ($d=+0.38$, $p=0.138$); exploratory (no cluster survives 8-test correction, min BH $q=0.12$; Supplementary Note 2). b, Subcluster composition (fraction of beta cells; mean +/- SEM; Mann-Whitney p): C0 declines ($p=0.002$) and C6 expands ($p=6.7e-4$), matching the published compositional shift; other clusters unchanged.

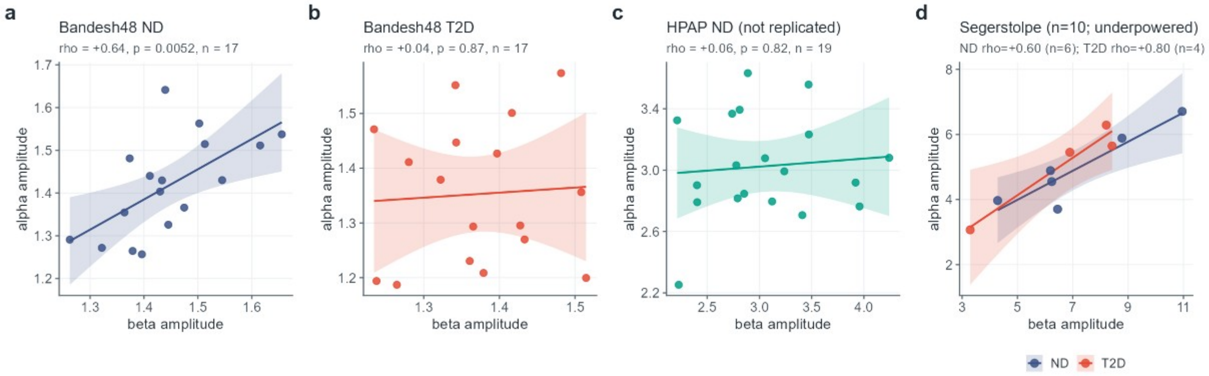


**Supplementary Figure S9 | Beta-alpha coupling is cohort-specific (not replicated).**

a, Bandesh48 ND donors (n=17): beta vs alpha amplitude, Spearman rho=+0.645 (p=0.005). b, Bandesh48 T2D donors (n=17): rho=+0.044 (p=0.87); coupling erosion vs ND donors permutation p=0.031. c, HPAP ND donors (n=19): rho=+0.06 (p=0.82) - not replicated. d, Segerstolpe (n=10): ND rho=+0.60 (n=6), T2D rho=+0.80 (n=4; underpowered, opposite direction). Lines: OLS fit with 95% CI band; rho: Spearman. The beta-alpha coupling observed in the discovery atlas is therefore reported as a cohort-specific observation only.
